# Effective concentration of native disordered linkers requires volume exclusion and specific interactions beyond polymer physics

**DOI:** 10.64898/2026.12.16.774697

**Authors:** Jiahuan Song, Yinghao Guo, Peiying Wang, Zhibin Han, Yiyu Wang, Lin Gan, Jian Ma, Bin Sun

**Author notes:** Contributed equally (Jiahuan Song, Yinghao Guo).

## Abstract

Intrinsically disordered linkers tether functional sites in multidomain proteins, enhancing binding through the effective concentration (*C*_eff_) effect. The quantitative framework for *C*_eff_ has been established using simplified synthetic systems, in which linkers follow classical polymer physics scaling. However, whether this framework applies to real physiological systems remains unresolved. Here, we investigated *C*_eff_ in two complex systems, the MLL-Menin-LEDGF ternary complex and the calcineurin (CaN) autoinhibitory system, using computational simulations and experimental assays. We show that polymer physics remains the primary framework governing *C*_eff_ but requires amendments, and we provide structural insights into their origins. For both systems, the simulation-based *E*_tether_ is largely described by polymer physics, despite the dramatic difference in linker amino acid composition between the systems. We additionally identify the volume-exclusion effect imposed by the scaffold protein as an indispensable correction to the basic model, and determine the magnitude of this effect. We further identify that specific interactions arising either from the large size of the tethered motif (in the MLL system) or from interactions between the folded domain and the linker (in the CaN system) are additional amendments for describing *C*_eff_ of native linkers. Our work provides an updated picture of linker-*C*_eff_ diagram for real physiological systems.

## 1 Introduction

Intrinsically disordered regions (IDRs) of substantial length (*>*30 residues) are present in approximately 44% of human protein-coding genes [1–4]. Beyond their roles as binding motifs, allosteric modulators, and signaling hubs, a significant fraction of IDRs function as flexible linkers that tether folded domains or functional sites within multi-domain proteins [5–7]. These linkers are not merely passive connectors; they can maintain cooperative inter-domain interactions and modulate biological activities [8–11]. These functions arise from the ensemble of linker conformations, which governs the spatial sampling and proximity of the tethered components, thereby mediating intramolecular or intermolecular interactions [12–15].

The functional effect of a linker in enhancing the interaction between its tethered partners is often conceptualized through the effective concentration (*C*_eff_) framework [16, 17]. *C*_eff_ is defined as the concentration of free interacting partners required to achieve the same binding rate or affinity observed when the partners are tethered (Fig. 1A). From a polymer physics perspective, a flexible linker undergoes thermal fluctuations, and its end-to-end distance follows a statistical distribution [5, 18]. Consequently, *C*_eff_ is determined by the probability that the two binding sites encounter each other within the conformational space accessible to the linker [9, 19, 20].

**Figure 1:**
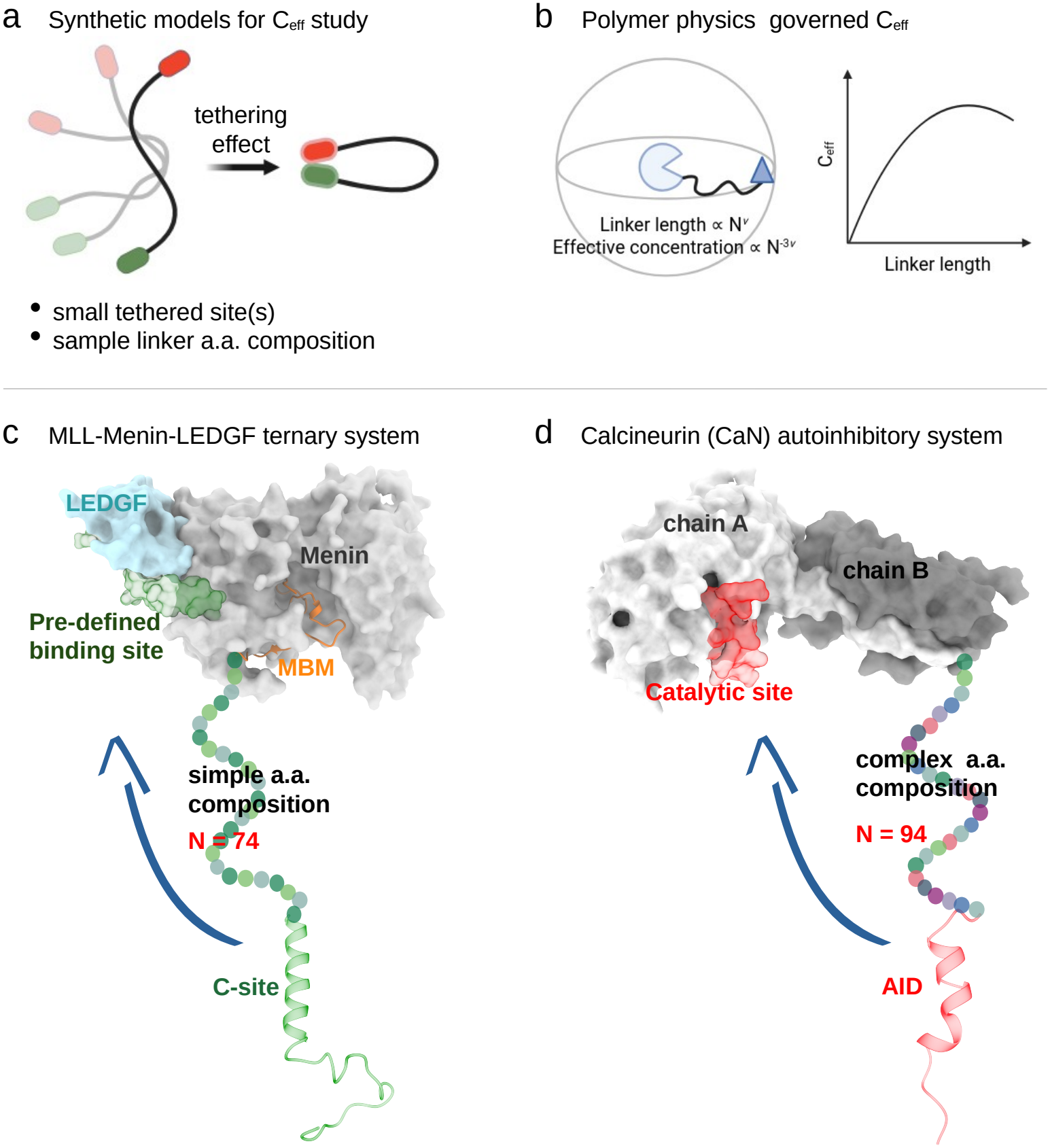
Study aims and outline. (a-b) Linkers in multidomain proteins can promote encounters between the sites they tether, thereby modulating function. Such tethering effects are often understood through the polymer-physics-governed effective concentration (*C*_eff_) framework, which has been established largely using synthetic model systems [10, 19, 21, 22]. (c-d) However, in physiologically complex systems, additional complexities–such as the presence of large folded proteins or domains and specific interactions among components–differ significantly from the synthetic models. In this work, we studied *C*_eff_ in two physiologically important systems: the MLL-Menin-LEDGF ternary system [30] and the calcineurin (CaN) system [32, 33]. Both systems have long native linkers that differ significantly in amino acid composition, and these linkers were missing in their respective crystal structures (PDB 3U88 and 1AUI [30, 35]). We explored whether and how the *C*_eff_ endowed by their linkers deviates from the standard polymer physics behavior often observed in synthetic models. Our aim is to provide a more comprehensive theoretical framework for understanding linker-mediated *C*_eff_ effects in physiologically complex systems.

This theoretical framework has been largely developed and validated using simplified, synthetic systems [10, 19, 21, 22]. For example, Sørensen *et al* developed a FRET-based reporter system to directly measure the *C*_eff_ of linkers tethering the MBD2-p66*α* coiled-coil interaction, and, using this model system, they validated the polymer scaling relation *C*_eff_ ∼ *N^−^*^3^*^ν^* for synthetic linkers [19]. In this framework, the Flory exponent *ν* reflects the linker’s conformational state, varying from 1/3 for a compact globule to ∼0.588 for a chain in a good solvent [5, 23–25]. However, whether this quantitative framework applies to real physiological systems still warrants validation, given that physiological systems are much more complex than synthetic models. Specifically, natural linkers possess diverse amino acid compositions, including charge patterning and sequence-specific interactions, which differ from the repetitive linkers (e.g., GS repeats) used in synthetic models. Second, native linkers often tether folded domains or binding motifs whose sizes are comparable to the linker’s end-to-end distance, whereas synthetic models intentionally use small probes to minimize their impact on chain statistics [19, 26, 27]. Even in reductionist models, the chemical identity of the tethered substrate can modulate kinetics in ways not predicted by polymer theory alone, suggesting that specific factors can amend the baseline scaling [28]. Last but not least, mutual influence between the linker and folded domains may exist in native physiological systems, which is also a key factor affecting linker conformational properties [29].

To address this gap, we investigated the governing factors of *C*_eff_ in two complex physiological systems: the MLL-Menin-LEDGF ternary complex, whose formation is vital for the onset of leukemogenesis [30, 31], and the calcineurin (CaN) autoinhibitory system, which regulates neurodevelopment and immune responses in a Ca^2+^-dependent manner [32–34]. Both systems contain naturally occurring long disordered linkers that tether helical functional sites capable of binding back to predefined binding sites formed within the large folded proteins (Fig. 1B). These linkers are unresolved in their crystal structures [30, 35] but are indispensable for *in vivo* function. Additionally, while the MLL linker residue composition is enriched in disorder-promoting residues (e.g., Gly, Ala, Ser), the CaN linker composition is more similar to that of folded domains. These two systems provide ideal models for investigating the functionality of naturally occurring linkers in complex physiological systems.

Using extensive multi-scale molecular dynamics (MD) simulations combined with experimental assays, we show that the polymer physics-based scaling law *C*_eff_ ∼ *N^−^*^3^*^ν^* remains the baseline model governing *C*_eff_, but important amendments that account for the additional complexity of native systems are needed for more accurate *C*_eff_ descriptions. These amendments include 1) a universal excluded-volume effect originating from the large folded protein body, which restricts the conformational space accessible to the linker compared with an isolated chain, and 2) system-dependent specific interactions–either between the tethered functional site and the folded protein (as in the MLL system) or between the linker itself and the folded protein (as in the CaN system)–that need to be considered. Benefiting from our MD-based characterization of *C*_eff_ we not only demonstrate the necessity of such amendments but also provide structural insights into their origins. Our findings establish a more comprehensive theoretical framework for understanding linker function in complex physiological contexts.

## 2 Methods and Theory

### 2.1 Atomistic structural preparation of the MLL-Menin-LEDGF and CaN systems

Both systems have resolved crystal structures (PDB 3U88 [30] and PDB 1AUI [35], respectively) in which the functional sites (e.g., the C-site of MLL and the autoinhibitory domain (AID) of CaN) are bound to their respective predefined binding sites. Below, we describe how we added the missing native linkers and several folded-domain regions in these two crystal structures.

For the MLL-Menin-LEDGF ternary system, PDB 3U88 [30] resolves residues 2-385, 402-459, and 548-583 of Menin; residues 6-15, 23-39, and 107-135 of MLL; and residues 348-429 of LEDGF. Missing segments of Menin were added using the full-length AlphaFold [36] model AF-O00255-F2 as a template, and LEDGF was used as in the crystal structure. We considered an MLL construct spanning residues 6-154 (MLL^6^*^−^*^154^), containing two Menin-binding motifs, MBM1 (residues 4-15) and MBM2 (residues 23-39), the 74-residue linker missing in PDB 3U88, and the C-terminal functional site (C-site, residues 114-154) [37]. This C-site consists of a helical segment followed by a C-terminal extension (residues 136-154); the latter is vital for MLL’s interaction with LEDGF [38], so we included it. This motivates our use of the MLL^6^*^−^*^154^ construct. MLL residues 136-154 were copied from PDB 2MTN [38] and pasted into PDB 3U88 after aligning LEDGF in the two structures. Instead of using a bound-state C-site, we manually moved the MLL C-site 50 Å away from the binding site in PDB 3U88 and then added the missing MLL residues to build the complete MLL^6^*^−^*^154^ construct. The fragments 6-15 and 23-39 of MLL were kept as they are in PDB 3U88. The long MLL linker and several missing residues between MBM1 and MBM2 were extracted from the AlphaFold2-predicted full-length MLL conformation (UniProt: Q03164) and then fused back to PDB 3U88. Thus, the prepared atomistic structure has the MLL C-site far away from its predefined site at the Menin-LEDGF interface but tethered by the long 74-residue linker. This structure was then used to build a Martini coarse-grained (CG) model for subsequent MD simulations.

For the CaN system, crystal structure PDB 1AUI [35] lacks the long 94-residue linker in CaN chain A (residues 373-466). The corresponding fragment from the full-length AlphaFold CaN chain A model AF-Q08209-F2 was extracted as a starting point for this linker. Since our subsequent simulations were primarily intended to explore the rebinding of AID to the predefined site after being tethered by the linker, we moved the AID 50 Å away from the binding site in PDB 1AUI and then fused the 94-residue linker between the AID and CaN chain A. This atomistic structure was then used to build the Martini coarse-grained model for subsequent simulations.

### 2.2 Martini coarse-grained MD (CGMD) simulations

The atomistic structures prepared above were used as starting structures to generate Martini 3.0 coarse-grained models [39, 40]. For the MLL ternary system, we considered variants of the native linker with different lengths as well as synthetic EK linkers. The atomistic models for these variants were based on the prepared PDB 3U88 model, and we directly replaced the native *N* = 74 linker with the desired linker variants. These atomistic models were then uploaded to the CHARMM-GUI web server [41] for CG model building and generation of MD input files. For the generated CG models, elastic network restraints with default Martini settings (i.e., a distance cutoff of 0.5 to 0.9 nm and a force constant of 500 kJ · mol*^−^*^1^ · nm*^−^*^2^) were introduced only to the folded parts of the model (e.g., Menin and LEDGF), with the linkers completely free from elastic network restraints.

For the MLL-Menin-LEDGF ternary system, the C-site was initially placed more than 50 Å from the target binding interface. The system was then solvated in a cubic water box using pre-equilibrated Martini waters, with a minimum distance between the protein and the box wall of 1.0 nm. The ionic strength was set to 0.15 M NaCl. The system was first energy-minimized for 3000 steps using the steepest descent algorithm. It was then heated from 0 K to 300 K over 0.5 ns under the NPT ensemble, with position restraints (4000 kJ · mol*^−^*^1^ · nm*^−^*^2^) applied to protein beads. Production simulations were run at 300 K and 1 bar for 5 *µ*s. During the production MD, we introduced harmonic restraints between LEDGF and Menin to keep these two proteins in the bound state, thus allowing us to focus on exploring the rebinding of the C-site to the predefined site. Backbone beads at the LEDGF-Menin interface were selected, and intermolecular harmonic potentials with a force constant of 1000 kJ · mol*^−^*^1^ · nm*^−^*^2^ were introduced between them and kept during the production MD using the [ `intermolecular_interactions` ] section in GROMACS. During production, the anchoring of MBM motifs from MLL to Menin beads was also achieved through the above-mentioned method; the beads selected for such restraints were those with intermolecular bead distances within 0.6 nm. A V-rescale thermostat (coupling constant 0.1 ps) and a Parrinello-Rahman barostat (coupling constant 2.0 ps) were used for temperature and pressure control, respectively, and a time step of 20 fs was used. Bond lengths were constrained with the LINCS algorithm [42]. For each case, multiple independent 5-*µ*s production runs were performed, with the C-site initially at different positions but all satisfying the *>*50 Å criterion. We also performed Martini CGMD of the isolated MLL linkers; the simulation followed the same protocol, except that no elastic restraints were used and no position restraints were introduced at the production stage.

For the CaN system, the same Martini CGMD protocol was applied. In this system, elastic network restraints were applied to the folded regions of chain A and chain B, with the linkers excluded from the elastic networks. Different linker variants in the complete system and in isolation were also simulated. Simulations were performed in GROMACS 2022.5 [43]. All MD simulations performed in this project are summarized in Table S1 and Table S2.

### 2.3 All-atom MD simulations

All-atom simulations were performed for the *N* = 74 linker of MLL in isolation and in the ternary system, and also for the *N* = 94 linker of CaN in isolation and in the complete autoinhibitory system. The same protocol was applied to all simulations. Specifically, the structure was parameterized with the Amber ff99SB-ILDN force field [44] and then solvated in a cubic box of OPC water with a minimum distance of 1.2 nm between the protein and the box wall. NaCl was added to neutralize the system, and the final ion concentration was 0.15 M. Hydrogen mass repartitioning was performed, allowing a maximum time step of 4 fs. The system was energy minimized for 20,000 steps, with the first 200 steps using steepest descent and the remaining steps using conjugate gradient. It was then heated from 0 to 100 K over 40 ps in the NVT ensemble and from 100 to 300 K over 200 ps in the NPT ensemble. Backbone harmonic restraints with a force constant of 5 kcal mol*^−^*^1^ Å*^−^*^2^ were applied during heating. A 400-ps equilibration was then performed in the NPT ensemble with the backbone restraints reduced to 1 kcal mol*^−^*^1^ Å*^−^*^2^. Production simulations were then initiated from the equilibrated system without any restraints in the NPT ensemble. The SHAKE algorithm was used to constrain bonds involving hydrogen [45]. The nonbonded cutoff was set to 12 Å, and long-range electrostatics were calculated using the particle-mesh Ewald (PME) method [46]. A time step of 2 fs was used during heating and equilibration, which was then increased to 4 fs during production.

### 2.4 Binding-region occupancy enhancement ratio (*E***_tether_**) of the linker and its relation to *C*_eff_

Here we used the MLL-Menin-LEDGF system as an example to demonstrate how we extracted *C*_eff_ from unbiased Martini CGMD simulations. For each independent Martini trajectory of the MLL system, C-site configurations were projected onto two structural coordinates: the RMSD relative to the LEDGF-bound configuration (*x*) and the RMSD relative to the Menin-bound configuration (*y*) in PDB 3U88. A normalized joint probability density, *p̂_j_*(*x, y*), was estimated separately for each trajectory using two-dimensional kernel density estimation (KDE), where *j* denotes the replicate. The binding-region occupancy for each replicate was defined as:

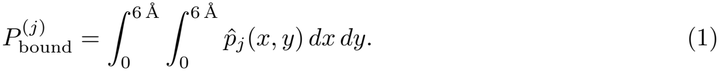

The 0-6 Å × 0-6 Å region was operationally defined as the capturing range of the groove. Visual inspection confirmed that configurations of C-site within this region are located near the binding site, supporting its use as a structural occupancy criterion. The same definition was applied to the tethered and untethered MLL systems.

For each MLL linker that has *N* residues, the average occupancy of the binding site by C-site over *M* simulation replicate was reported:

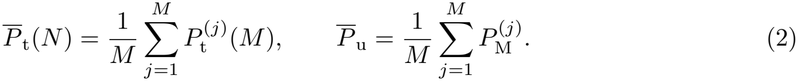

Subscripts t and u denote tethered and untethered systems, respectively. We defined the tethering enhancement factor as:

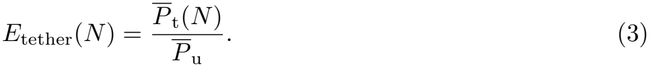

The relation of our calculated *E*_tether_ to *C*_eff_ can be inferred from the following equilibrium binding model. Assuming the C-site has an unchanged dissociation constant (*K_D_*) toward the predefined site in isolation and when tethered, the probabilities of the site being occupied by the C-site are:

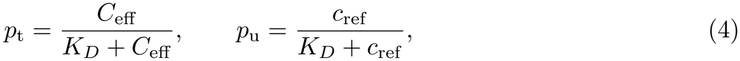

where *c*_ref_ is the constant reference concentration in the untethered state. We then have

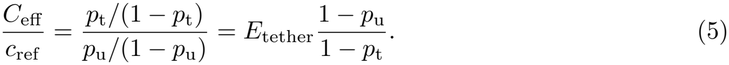

When both occupancies are small, the last correction factor approaches unity and

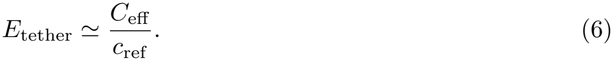

Thus, *E*_tether_ can be safely regarded as an approximation of *C*_eff_. The CaN system follows the same strategy to calculate *E*_tether_.

### 2.5 Fitting dimensionless *E***_tether_** to polymer statistics

For a Gaussian endpoint distribution with root-mean-square end-to-end distance *cN^ν^*, the effective concentration at target separation *d* is defined as [17, 19]:

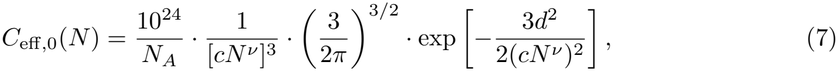

where *c* (nm) is the statistical segment length per residue, *N_A_* is Avogadro’s number, and the factor 10^24^*/N_A_* converts number density in nm*^−^*^3^ to molar concentration. To allow the fitting of our simulation-based dimensionless *E*_tether_ to the above model, Eq. 7 can be rewritten as:

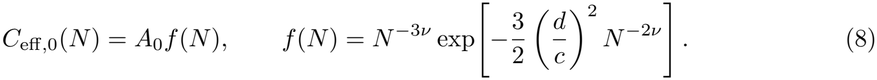

The function *f* (*N*) is dimensionless, while

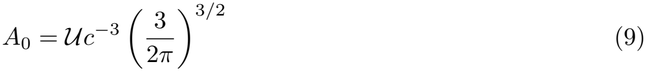

is a constant concentration scale with *U* = (10^24^ nm^3^ L*^−^*^1^)*/N_A_*. We fit *E*_tether_ against *f* (*N*), leaving a prefactor *P* as a free parameter:

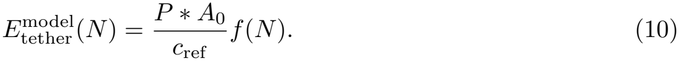

During nonlinear least-squares fitting, *A*_0_, *c*_ref_ (assumed to be 1 mM), and *c* = 0.485 nm are constants. For the MLL system, *d* = 4.2 nm, and *ν* = 0.491 for the native linker and *ν* = 0.545 for the EK linker. For CaN, *d* = 5.2 nm and *ν* = 0.501 were used. The fitted *P* values have a clear physical interpretation, as they mainly reflect the volume exclusion effect of the scaffold protein on the linker’s ensemble properties [17], with *P* = 1 corresponding to a free linker (no exclusion) and *P >* 1 indicating clear volume exclusion.

### 2.6 Volume-based well-tempered metadynamics (WT-MetaD) simulations

Atomistic volume-based WT-MetaD was performed on the MLL ternary complex with the C-site tethered by an *N* = 7 linker. The starting structure was based on the prepared PDB 3U88, with the C-site initially in the unbound state. The system was parameterized with the CHARMM36m force field and solvated in a cubic TIP3P water box [47] with a 1.0 nm buffer thickness and 0.15 M NaCl. During WT-MetaD, the Menin-LEDGF scaffold was fixed using position restraints, and the position of the C-site relative to the predefined binding pocket was described by a polar coordinate system. Specifically, the origin was defined as the center of the binding pocket, which is the center of mass (COM) of the C*_α_* atoms of residues from MLL and LEDGF that are within 4.5 Å of the C-site in PDB 3U88. The COM of the C-site relative to the origin was characterized by three CVs: 1) *ρ*: the radial distance between the pocket and the C-site; 2) *θ*: the polar angle, with a period of [0*, π*]; and 3) *ϕ*: the azimuthal angle, with a period of [−*π, π*]. The GROMACS-2022.5 package with the PLUMED 2.8 [48] patch was used to conduct the volume-based WT-MetaD.

Minimization, heating, and equilibration followed the MD protocol described above. Volume-based WT-MetaD started from the equilibrated system. Bias potentials were deposited onto the three CVs to force the system to explore new states; after convergence, the free energy surface (FES) projected along the chosen CVs can be recovered [49]. The Gaussian widths were set to *σ* = 0.15 nm, *π/*16 rad, and *π/*8 rad for *ρ*, *θ*, and *ϕ*, respectively. The initial Gaussian height was 0.5 kJ mol*^−^*^1^, with a bias factor of *γ* = 10. The deposition interval was every 500 steps (with a step size of 2 fs), and the time-dependent bias potential was recorded in the HILLS file. The total simulation production run length for the WT-MetaD was 0.5 *µ*s.

Notably, during the volume-based WT-MetaD, sampling of the C-site was constrained within a sphere of radius *ρ_s_* = 3.2 nm by applying a repulsive potential at the boundary of the spherical constraint [50]:

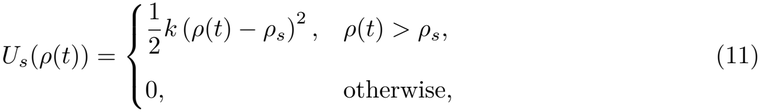

where *k* is the force constant of 500 kJ mol*^−^*^1^ nm*^−^*^2^. The application of such a restraining potential causes a change in the translational entropy of the solvated states, and the correction to the binding free energy due to this constraint can be estimated as [51, 52]:

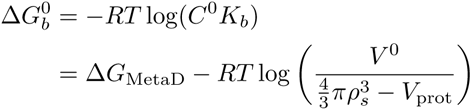

where *R* is the gas constant, *T* the system temperature, *K_b_* the binding constant, *V* ^0^ = 1660 Å^3^ the standard volume, *C*^0^ its reciprocal, Δ*G*_MetaD_ the binding free energy obtained by WT-MetaD, and *V*_prot_ the volume of the protein inside the restraining potential [50]. Three independent 0.5-*µ*s volume-based WT-MetaD simulations were performed. Scripts used for all MD data analysis and fitting were available at https://github.com/bsu233/bslab/tree/main/2026LinkerCeff.

### 2.7 Protein expression and purification

We expressed four proteins from the MLL ternary system for experimental assays. First, a LEDGF-Menin fusion protein consisting of an N-terminal LEDGF protein (residues 348 to 429), a ten-residue GGGGSGGGGS linker, and a C-terminal Menin protein (residues 2 to 610) was expressed. Second, three MLL constructs were expressed: MLL^6^*^−^*^154^ (MLL1 protein residues 6-154), MLL^6^*^−^*^113^ (residues 6-113), and MLL^114^*^−^*^154^ (residues 114-154). The LEDGF-Menin fusion protein was expressed in suspension-adapted HEK293F cells using a mammalian expression system. The fusion protein was expressed with a GST tag and purified using a GST affinity purification kit according to the manufacturer’s instructions. The three MLL constructs were cloned into the pET22b expression vector and expressed in *Escherichia coli* Rosetta cells. Recombinant protein expression was induced with isopropyl *β*-D-1-thiogalactopyranoside (IPTG). The expressed MLL constructs were purified by Ni^2+^ affinity chromatography. Purified proteins were concentrated using centrifugal ultrafiltration devices (Merck), and protein purity was assessed by SDS-PAGE.

### 2.8 Surface plasmon resonance (SPR) measurements

The binding affinities of the MLL constructs to the LEDGF–Menin fusion protein were determined by SPR using a Biacore 8K system. All measurements were performed at 37℃ in PBST running buffer. The LEDGF–Menin fusion protein was immobilized on a Series S Sensor Chip CM5 by standard amine coupling according to the manufacturer’s instructions. Serial dilutions of MLL^6^*^−^*^154^, MLL^6^*^−^*^113^, and MLL^114^*^−^*^154^ were injected over the LEDGF–Menin-immobilized surface. Association and dissociation phases were recorded for each concentration. After each binding cycle, the sensor surface was regenerated with 10 mM glycine-HCl, pH 2.0, to restore the baseline before the next injection. Binding responses were reference-subtracted, and the resulting sensorgrams were analyzed using Biacore evaluation software. Where applicable, kinetic parameters, including the association rate constant (*k_on_*), dissociation rate constant (*k_off_*), and equilibrium dissociation constant (*K_D_*), were determined by fitting the concentration-dependent sensorgrams.

## 3 Results

### 3.1 Presence of the linker enhances the propensity of the C-site to bind back to the predefined groove

We first focused on the MLL-Menin-LEDGF ternary complex, in which MLL has a long naturally occurring linker (*N* = 74) that is missing in the resolved ternary complex structure (Fig. 2a). In this ternary system, the Menin protein, a 610-residue scaffold protein [53], interacts with the N-terminal region of mixed lineage leukemia protein 1 (MLL1) and LEDGF, and formation of the ternary complex is essential for leukemogenesis [31]. An MLL N-terminal region spanning residues 6-154 was studied here. It contains two Menin-binding motifs, MBM1 and MBM2, an *N* = 74 linker, and a C-terminal functional site (C-site) that binds to a groove at the Menin-LEDGF interface (Fig. 2b). Notably, MLL mainly relies on the MBM1 and MBM2 motifs to bind Menin (with *K_D_* values of 49 nM and 1400 nM, respectively [37, 54]), and these two motifs thus serve as the anchor points of the linker.

**Figure 2:**
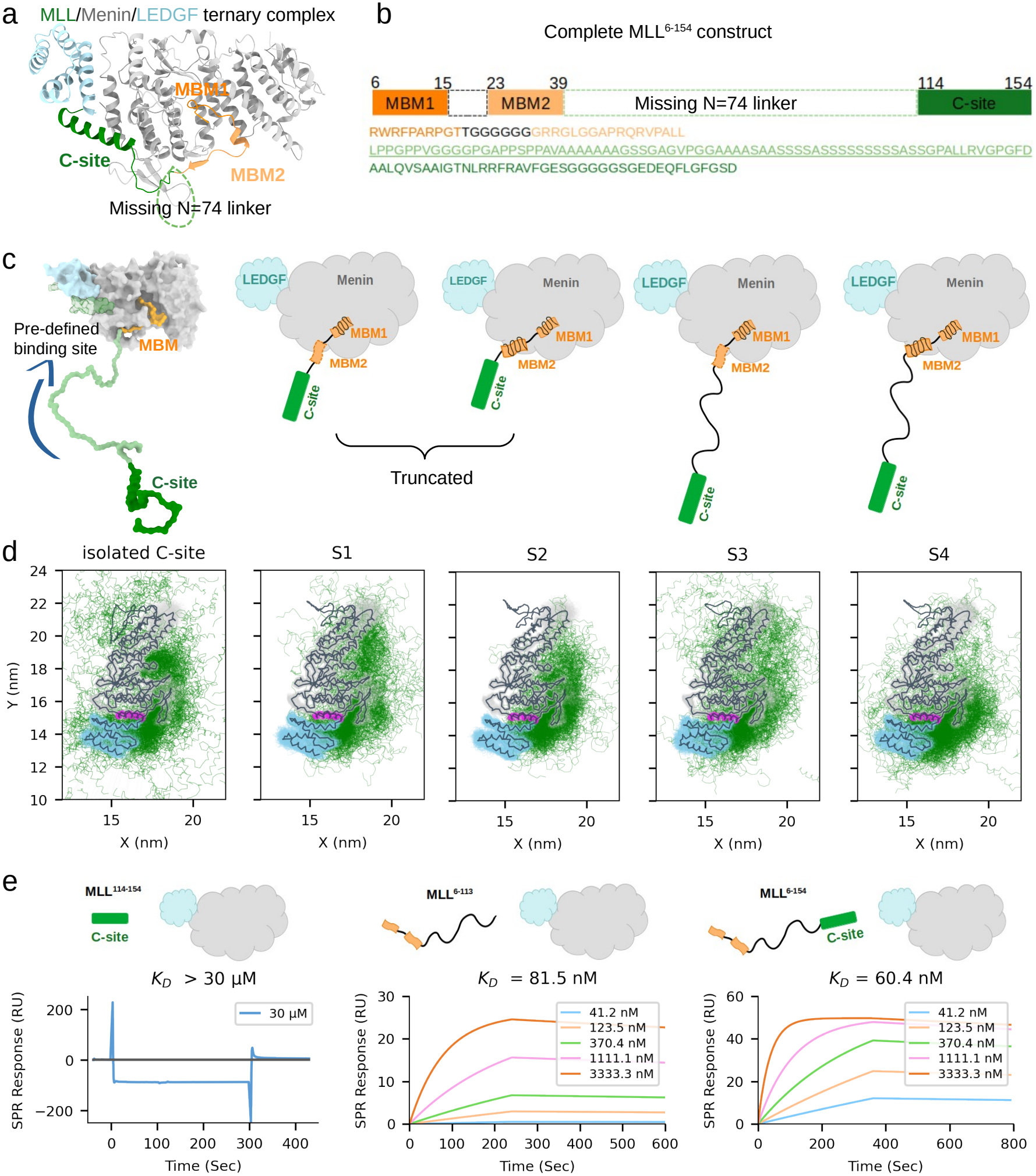
The MLL long linker promotes C-site binding to the Menin-LEDGF scaffold. (a) Resolved MLL-Menin-LEDGF ternary complex crystal structure (PDB 3U88 [30]), in which the MLL C-site binds at a groove at the Menin-LEDGF interface. A 74-residue linker in MLL between the C-site and MBM2 is missing in the crystal structure. (b) An MLL construct spanning residues 6-154 was studied in this work. The sequence of the *N* = 74 linker between MBM2 and the C-site is underscored. (c) Five simulation systems (one control and S1-S4) differing in the presence of the MLL *N* = 74 linker and in the treatment of MBM2 (either anchored to Menin or free, whereas MBM1 was always anchored to Menin in all systems) were considered. The C-site was initially placed *>*50 Å from the Menin-LEDGF scaffold. Multiple 5-*µ*s unbiased Martini CGMD simulations were performed for each system. (d) Projection of the C-site from accumulated Martini CGMD trajectories onto a 2D plane after alignment on the Menin-LEDGF complex. The C-site is shown as green lines, and the magenta helix depicts the native binding pose of the C-site in the ternary complex. (e) SPR experiments measuring the affinities of the different MLL constructs binding to a Menin-LEDGF fusion protein.

To examine how the presence of MLL’s disordered linker influences the C-site’s propensity to bind the predefined groove, we constructed four systems (S1-S4) that differ in (i) whether the full 74-residue linker connects MBM2 and the C-site, and (ii) whether MBM2 is anchored to Menin or allowed to diffuse freely (Fig. 2c). System S4 represents the native biological context, in which both MBM1 and MBM2 were anchored to Menin, reflecting their respective strong binding toward Menin [37, 54].

Fig. 2d shows the control setup, in which the isolated C-site of MLL was placed away from the Menin-LEDGF binary complex and simulated by Martini CGMD to test whether it can bind back spontaneously. Projection of the accumulated trajectories onto a two-dimensional conformational space revealed that the C-site samples broadly across the surface of the Menin-LEDGF complex (Fig. 2d). Notably, the sampling was biased toward one side of the complex, and a region of high sampling density coincided with the predefined groove, suggesting that the isolated C-site possesses an intrinsic, albeit weak, binding propensity toward its predefined binding site.

Compared to the isolated C-site case, both the anchoring state of MBM2 and the presence of the long linker influenced the C-site’s propensity to bind the groove (Fig. 2d), with the linker exerting a more pronounced effect. Specifically, when MBM2 was anchored (S2 and S4), C-site sampling became more concentrated around the groove relative to systems with free MBM2 (S1 and S3). Furthermore, the enhancing effect of the linker was evident when comparing S1 versus S3 and S2 versus S4: inclusion of the linker substantially confined C-site sampling to the vicinity of the groove. For system S4, which recapitulates the native context, the C-site sampled a single dominant region corresponding to the functional binding groove (Fig. 2d), indicating the highest propensity to form the ternary complex. Time-dependent distances between the COM of the C-site and the groove corroborated these findings, showing that S4 exhibited the smallest separation throughout the simulation (Fig. S1).

To experimentally verify the binding enhancement in the S4 system, we measured the binding affinities of the isolated C-site, a C-site-deleted MLL^6^*^−^*^113^ construct, and the full MLL^6^*^−^*^154^ construct toward a Menin-LEDGF fusion protein by SPR (Fig. 2e). The MLL^6^*^−^*^113^ construct without the C-site exhibits strong binding (*K_D_* = 81.5 nM) toward Menin-LEDGF, owing to the MBM1 and MBM2 interactions with Menin. Despite this strong binding, adding a C-site to MLL^6^*^−^*^113^ increased the affinity approximately 1.35-fold (*K_D_* = 60.4 nM for the full MLL^6^*^−^*^154^ construct versus 81.5 nM for MLL^6^*^−^*^113^). This indicates that the tethered C-site contributes to binding, especially given that the isolated C-site showed only a barely detectable SPR signal at a high concentration of 30 *µ*M (*K_D_ >* 30 *µ*M). These data suggest that a tethered C-site binds more strongly than an isolated one to the Menin-LEDGF complex.

### 3.2 Quantification of binding enhancement reveals a length-dependent effect of the MLL linker

We next quantified the extent of the linker-mediated change in the C-site’s binding propensity toward the Menin-LEDGF complex. For each Martini CGMD run, we projected the trajectory onto a two-dimensional landscape defined by two structural metrics: the RMSD of sampled C-site conformations relative to the LEDGF-bound configuration residues 394-405 and 410-427; *x*-axis) and the RMSD relative to the Menin-bound configuration (residues 83-100; *y*-axis) in PDB 3U88 (Fig. 3a). For the isolated C-site, Fig. 3b shows that although the dominant sampled states lie far from the groove (RMSD range 6-12 Å for both metrics), configurations resembling the native ternary binding mode are still visited, confirming that the free C-site possesses an intrinsic but weak propensity to engage the groove. To quantify the binding propensity, we defined a metric 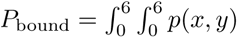, which integrates the probability density of the C-site within the 0-6 Å × 0-6 Å RMSD region, representing conformations that have entered the “capturing range” of the groove. Visual inspection confirmed that sampled C-site configurations within this threshold are indeed close to the groove, supporting the metric (Fig. 3a).

**Figure 3:**
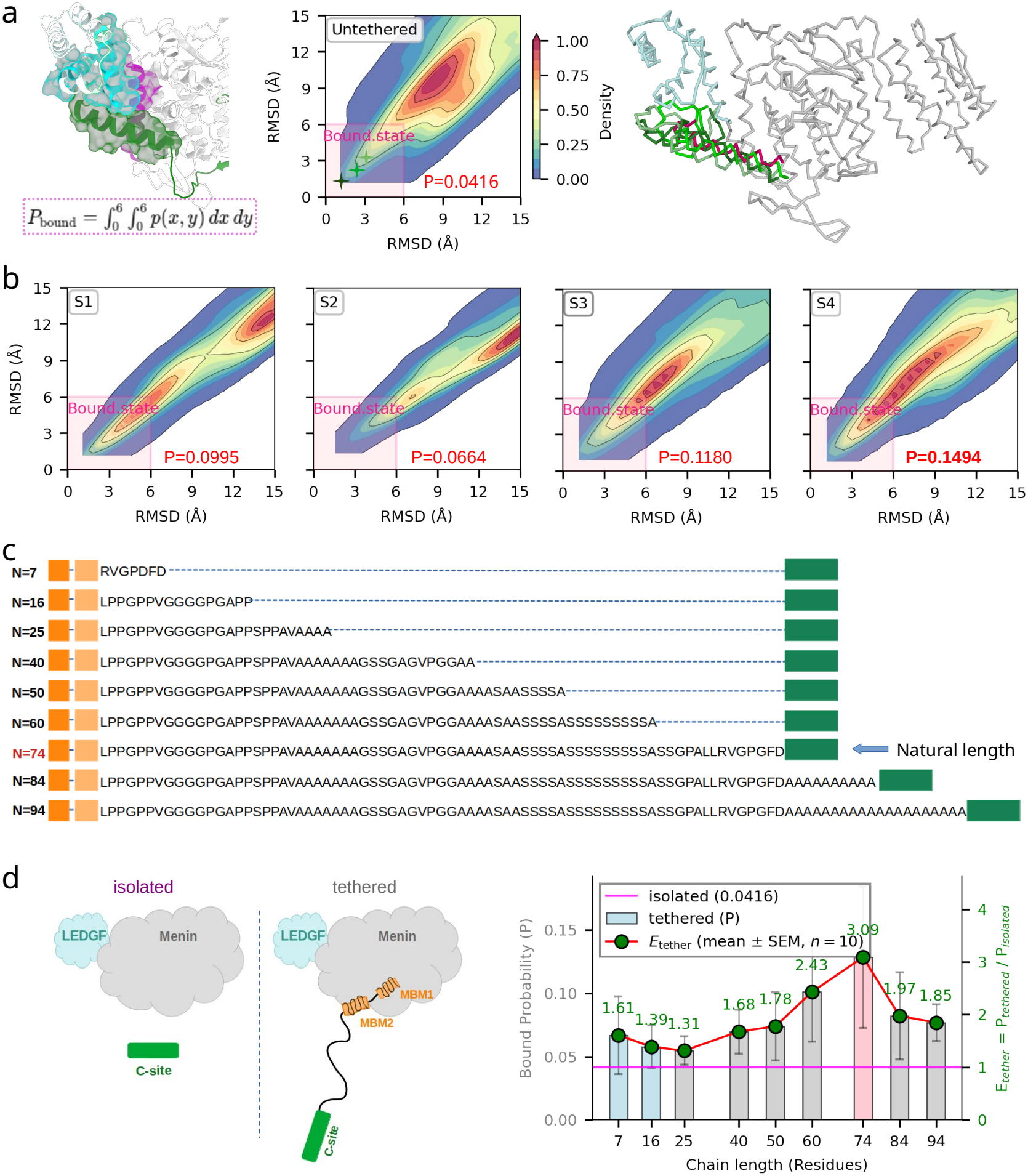
Length-dependent effect of the MLL linker in promoting binding-site occupancy. (a) Definition of the two RMSD metrics used to project C-site sampling. The *x*-axis is the RMSD to the LEDGF-MLL configuration (cyan and green) in PDB 3U88, and the *y*-axis is the RMSD to the Menin-MLL configuration (magenta and green). A representative landscape from one free C-site Martini CGMD run is shown. The "capturing" region is defined as the 0-6 Å *×* 0-6 Å area on this landscape, and *P*_bound_ is defined as the integrated density over this region (see Methods for details). Three structures marked by asterisks within the capturing region are shown alongside to demonstrate that the C-sites resemble the bound-state configuration. (b) *P*_bound_ values for the four systems simulated in Fig. 2c. (c) Construction of a series of MLL linkers with varying lengths. The RMSD landscapes of these linkers are shown in Fig. S3. (d) Schematic illustrating the definition of *E*_tether_ and its linker-length-dependent values calculated from our Martini CGMD trajectories.

We calculated *P*_bound_ for the four systems previously described (Fig. 2c). System S4, representing the native physiological context, exhibited the highest binding probability, with *P*_bound,S4_ = 0.1494. The corresponding enhancement over the untethered C-site was *P*_bound,S4_*/P*_isolated_ = 3.09. To relate the change in binding-site occupancy endowed by linkers to the *C*_eff_ concept, we defined *E*_tether_ = *P*_tethered_*/P*_isolated_ as the binding-site occupancy enhancement ratio of the linker and demonstrated in Sect. 2.4 that *E*_tether_ can approximate *C*_eff_. We then replaced the native *N* = 74 linker with linkers of different lengths (Fig. 3c) in the S4 system and found that *E*_tether_ has a clear length-dependent change (Fig. 3d): *E*_tether_ increases as the linker length changes from *N* = 25 to 74 residues, reaching a maximum of 3.09 at the native *N* = 74 linker, and then declines as the linker becomes longer. Notably, while the native *N* = 74 linker yields the maximum *E*_tether_, it does not affect the binding strength of the C-site at the groove (Fig. S2). Interestingly, the values of *E*_tether_ at the shortest linkers (*N* = 7 and 16) are *>* 1 and notably exceed the value observed for *N* = 25, suggesting that short linkers may employ additional mechanisms to promote binding.

### 3.3 Polymer statistics describe the broad length dependence, with short-linker deviations

To characterize the structural properties the MLL linker, we calculated the radius of gyration (*R_g_*) of the linker in isolation and within the ternary complex based on Martini CGMD simulations. Fitting the *R_g_* data to the polymer scaling relation (*R_g_* = *ρ*_0_*N^ν^* [55]) yielded Flory exponents of *ν* = 0.496 and 0.491 for the free linker and in the ternary state, respectively (Fig. 4a), in agreement with the theoretical value for an ideal chain (*ν* = 0.5). Atomistic MD simulations of the native *N* = 74 linker verified that in the ternary state, only very few intermolecular hydrogen bonds were formed between the linker and the Menin-LEDGF scaffold, and the intramolecular hydrogen bonds of the linker were comparable to those in free linkers (Fig. 4b). Additionally, the linker in both states mainly adopts a coil conformation, with almost no helical or other secondary structures detected (Fig. S4). These data indicate that the MLL linker are entropic spacer in nature and behaves as a random coil governed by thermal fluctuations.

**Figure 4:**
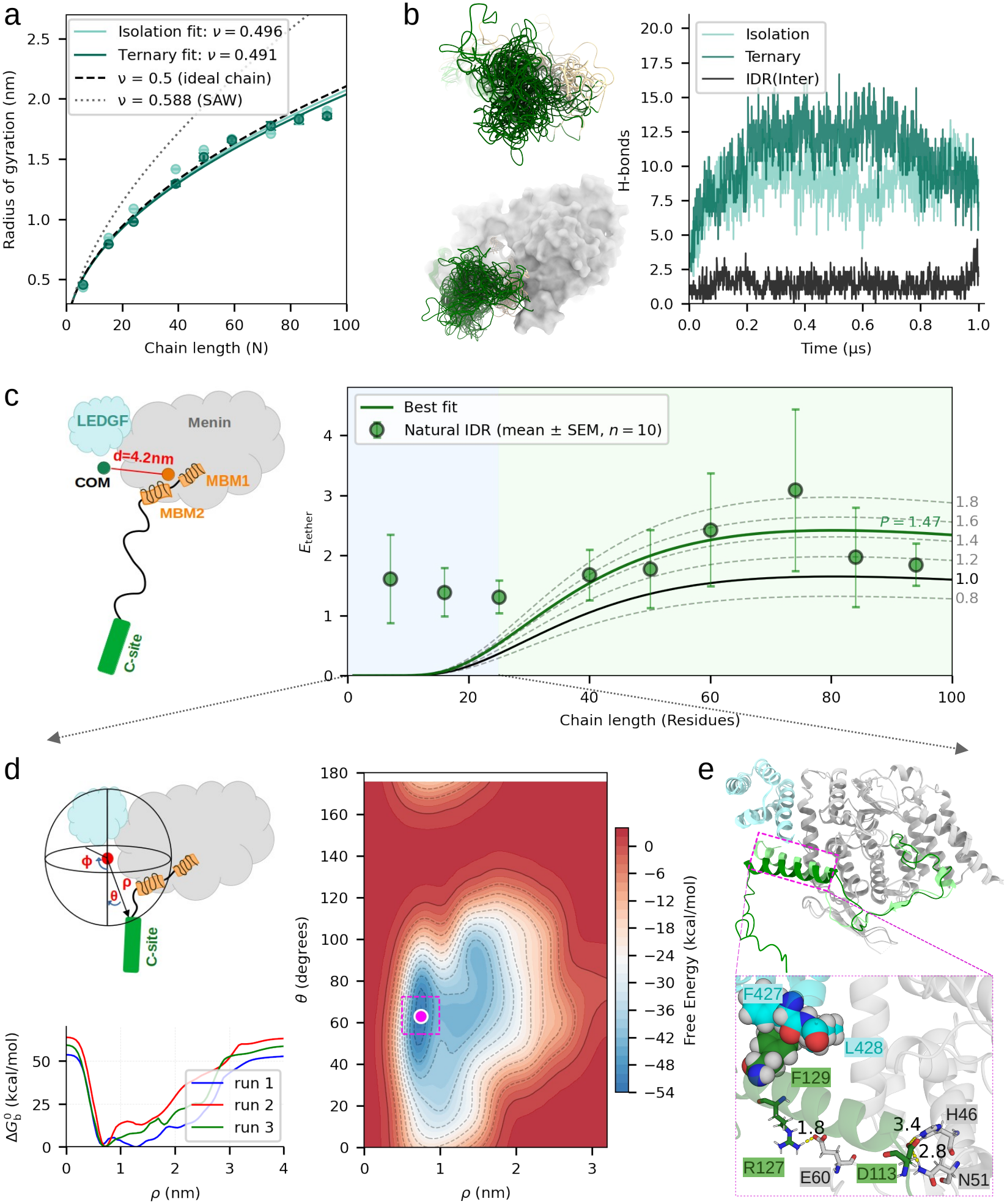
Fitting *E*_tether_ of native MLL linkers to the polymer model. (a) Fitting of Martini CGMD-sampled *R_g_* of MLL linkers in isolation and within the ternary complex to the polymer scaling relation (detailed *R_g_* values are shown in Fig. S6). (b) Time-dependent number of hydrogen bonds within the linker (*N* = 74) and between the linker and the scaffold protein (where applicable). Data are from 1-*µ*s all-atom MD simulations. (c) Fitting of Martini CGMD-derived *E*_tether_ (mean *±* SEM, *n* = 10) to Eq. 10, using *d* = 4.2 nm as the target separation and *ν* = 0.491 from panel (a). Gray dashed curves show Eq. 10 with prefactors *P* ranging from 1.0 to 1.8. Light blue and light green backgrounds indicate the short-linker (*N <* 25) and long-linker (*N ≥* 25) regions, respectively. (d) Schematic definition of the three reaction coordinates used in atomistic volume-based WT-MetaD on the *N* = 7 construct. The reweighted Δ*G*_b_^0^ along *ρ*, and a slice of the two-dimensional landscape in the *θ*-*ρ* plane from run 1 (the lowest-energy configuration is marked by a magenta dot). (e) Superimposition of the lowest-energy configuration onto PDB 3U88, with key residues stabilizing the C-site shown as spheres and sticks.

We next explored whether the simulated *E*_tether_ could be explained by polymer physics. We fitted *E*_tether_ via Eq. 10, using *d* = 4.2 nm as the target separation and *ν* = 0.491 for linkers in the ternary system. The *E*_tether_ values for linker lengths from *N* = 25 to 94 can be well fitted to Eq. 10 using nonlinear least-squares fitting (Fig. 4c). The best fit yielded a prefactor *P* of 1.47 in Eq. 10, indicating that the Menin-LEDGF scaffold exerts a volume exclusion effect on the linker’s ensemble properties. Compared with a theoretical model with *P* = 1 (i.e., no volume exclusion), our best fit clearly shows that the volume exclusion effect considerably increases *C*_eff_.

We also noticed that for short linkers (*N* = 7 and 16), the polymer model fails to capture the simulated *E*_tether_ values, which are larger than the polymer-predicted values that approach zero due to the steep distance penalty in the Gaussian term. We speculated that this deviation may be caused by specific interactions between the C-site and the Menin-LEDGF binary complex. To test this, we plotted the interaction energy landscape between the C-site and the Menin-LEDGF complex using volume-based WT-MetaD (Fig. 4d). The reweighted 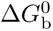 profiles as a function of the radial distance to the groove center, *ρ*, from three independent 500 ns WT-MetaD trajectories were highly consistent and all showed an energy minimum around *ρ* = 0.7 nm (Fig. 4d), indicating converged sampling. A slice of the two-dimensional landscape in the *θ*-*ρ* plane at fixed *ϕ* = −80*^◦^* from one trajectory more clearly shows a dominant low-energy state at *ρ* ∈ [0.5, 1.0] nm and *θ* ∈ [40*^◦^,* 80*^◦^*], and the low-energy structure overlaps with the native C-site binding configuration in PDB 3U88 (C-site RMSD of 2.5 Å, Fig. 4e). In the low-energy structure, the C-site forms multiple specific interactions with the groove, involving salt-bridge and hydrophobic stacking interactions with Menin and LEDGF residues that constitute the groove (Fig. 4e). Examination of the other two volume-based WT-MetaD trajectories consistently shows a similarly located low-energy state in the 2D landscape (Fig. S5), suggesting that there exists a funneled interaction energy landscape between the C-site and the groove. This may explain the larger simulated *E*_tether_ at short linker lengths, as these linkers initially constrain the C-site to the vicinity of the groove, where the funnel promotes C-site binding.

In summary, we showed that a polymer model with a prefactor *P* can well explain the simulated *E*_tether_ for linker lengths *N >* 25. At short linker lengths, we demonstrated that these exists an interaction energy funnel between C-site and Menin-LEDGF that promotes the C-site’s binding back to the groove.

### 3.4 Substitution of native MLL linkers with EK synthetic linkers follows the same volume-exclusion-prefactored polymer model

We have demonstrated that the native MLL linker behaves as an ideal chain both in isolation and within the ternary complex, with scaling exponents close to *ν* = 0.5. This is expected because the native MLL linker sequence is enriched in alanine, glycine, and serine residues, which are characteristic of entropic spacer sequences that minimize interactions with folded domains. This sequence feature suggests that replacing the native MLL linker with other entropic spacer-like sequences should produce similar binding enhancement. To test this hypothesis, we selected synthetic linkers composed of alternating glutamate (E) and lysine (K) residues with well-mixed charges (Fig. 5a). Such linkers are known to behave as self-avoiding walks (SAWs) with a theoretical scaling exponent of *ν* = 0.588 [56]. We verified by Martini CGMD that these EK linkers exhibited very close Flory exponents of *ν* = 0.545 and *ν* = 0.550 in isolation and within the ternary complex, respectively (Fig. 5b), indicating minimal interactions between the linkers and the Menin-LEDGF scaffold. Notably, these values are also consistent with the theoretical value of *ν* = 0.588 reported for such EK linkers [56], suggesting that EK linkers in the ternary complex behave as SAW chains.

**Figure 5:**
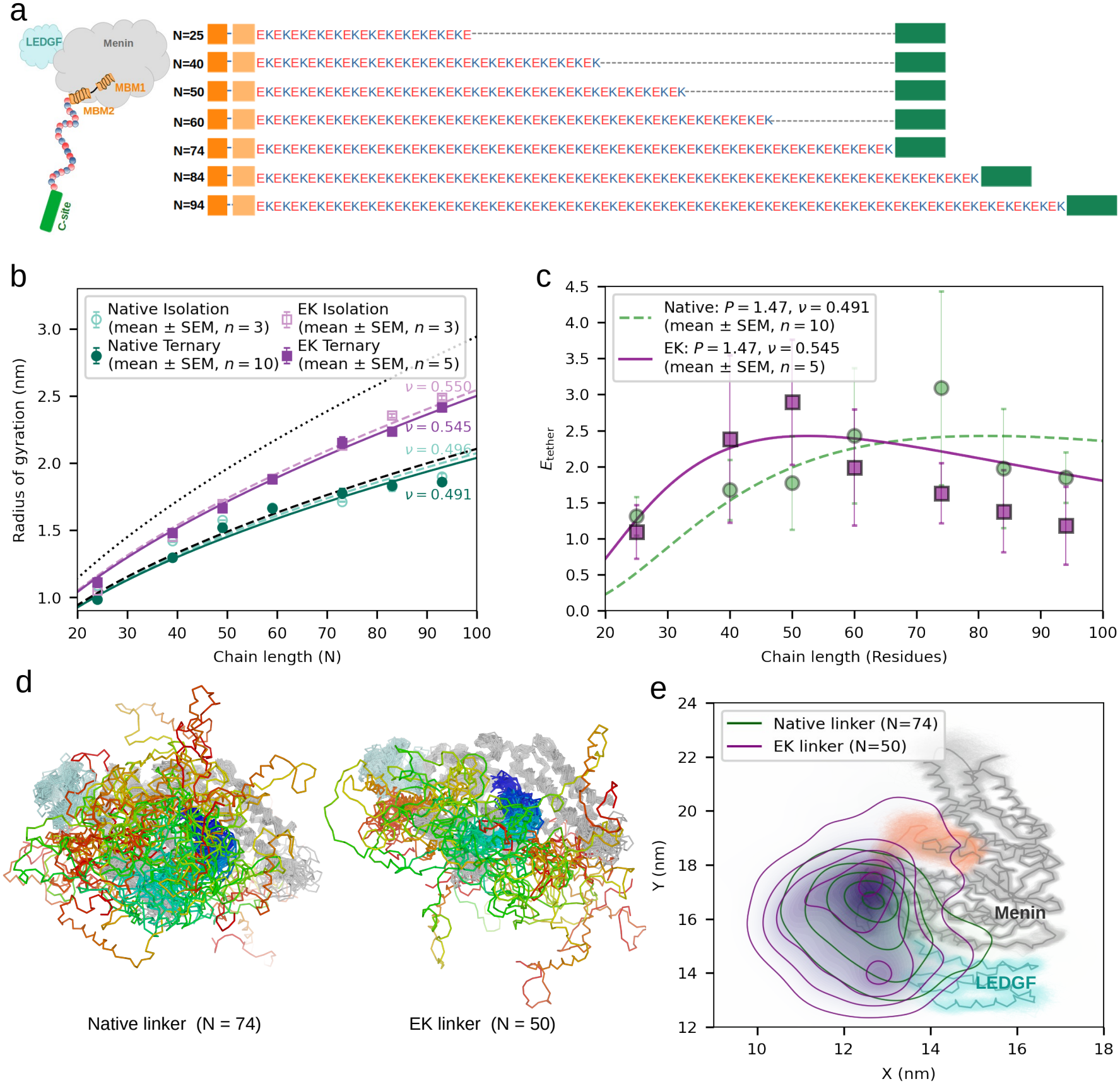
Fitting *E*_tether_ of EK linkers to the polymer model. (a) Seven EK linkers with well-mixed charge distributions (i.e., *κ* = 0 as defined by [56]) spanning lengths from *N* = 25 to 94 were constructed and were used to replace the native linkers in the S4 system of the MLL-Menin-LEDGF ternary complex. (b) *R_g_* scaling of EK linkers and native MLL linkers in isolation and in the ternary complex (detailed values were shown in Fig. S7). (c) Fitting of *E*_tether_ to the polymer model via Eq. 10. The best-fit curves for the EK linker (purple) and the native linker (green) are shown. (d) Representative Martini CGMD-sampled linker conformations for the optimal EK (*N* = 50) and native MLL (*N* = 74) linkers. (e) 2D projection of C-termini of EK (*N* = 50) and native MLL (*N* = 74) linker conformations after aligning the N-termini of these linkers. The contour density maps are shown.

We showed that simulation-derived *E*_tether_ values of these EK linkers can also be well fitted to the polymer model (Eq. 10) using *ν* = 0.545. Comparable to the native linker fitting, the EK linker achieves a similar maximum *E*_tether_ of around 3, yet it reaches this maximum at *N* = 50, whereas the native MLL linker reaches it at *N* = 74. This can be rationalized by the fact that EK linkers are more extended and swollen (*ν* = 0.545) than the native MLL linker (*ν* = 0.491), as illustrated by the representative linker conformations in Fig. 5d.

More importantly, the best fit for EK linkers yielded the same *P* factor value of 1.47 as that obtained for the native linker fitting (Fig. 5c). This suggests that these two types of linkers, despite having different sequence features, experience the same extent of volume exclusion from the Menin-LEDGF scaffold. To visualize this volume exclusion effect, we projected the linker C-termini onto a two-dimensional plane after aligning the linker N-termini, using Martini CGMD-sampled linker conformations (*N* = 50 EK linker and *N* = 74 native linker). The C-termini density contour maps of the *N* = 50 EK linker and the *N* = 74 native linker, when attached to the Menin-LEDGF scaffold, largely overlap, demonstrating a similar degree of conformational restriction imposed by the folded domains on the two linker types (Fig. 5e).

### 3.5 The calcineurin system reveals context-dependent linker statistics in addition to the volume-exclusion effect

Both the native MLL linker and the synthetic EK linkers represent typical entropic spacers. We next investigated whether the polymer-based description of *C*_eff_ extends to CaN, whose native regulatory linker differs substantially in composition from MLL. At basal Ca^2+^ levels, CaN is autoinhibited by its autoinhibitory domain (AID, a 20-residue helix), which occupies the catalytic site (Fig. 6a). Similar to the MLL system, a 94-residue disordered linker tethers the AID to an anchor point located approximately 5.2 nm from the catalytic site (Fig. 6a). We previously verified experimentally that the linker length can modulate the autoinhibitory strength [34]. Although the native CaN linker is disordered, its composition exhibits a broad distribution of amino acid types, in contrast to the limited number of residue types in the native MLL linker (Fig. 6b).

**Figure 6:**
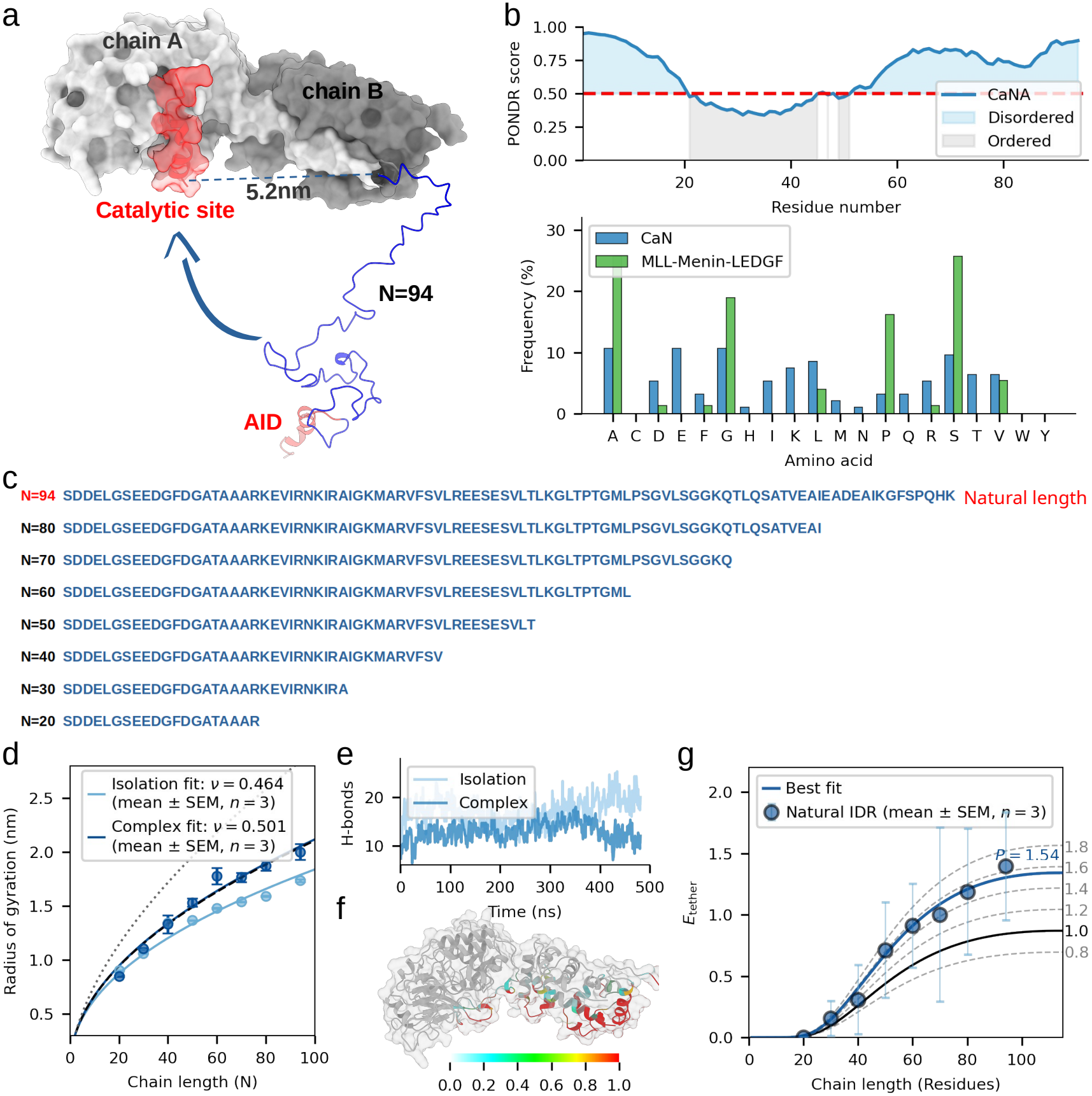
Effective concentration effect of the CaN linker. (a) Heterodimeric structure of CaN containing a catalytic chain A and a regulatory chain B (PDB 1AUI [35]). The C-terminal 20-residue AID domain of chain A binds to a predefined catalytic site to autoinhibit CaN at basal Ca^2+^ levels. The AID is tethered by a long 94-residue linker that is unresolved in the crystal structure. (b) PONDR [57] disordered score of the native CaN linker and its amino acid composition comparison with the native MLL linker. (c) Seven shorter CaN linker variants were constructed by truncating the native linker’s C-terminal residues. (d) *R_g_* scaling of the CaN linker in isolation and within the complete CaN system as determined by Martini CGMD simulations (detailed *R_g_* values were shown in Fig. S9). (e) Atomistic 500 ns MD simulation of the *N* = 94 CaN linker in isolation and within the complete CaN system. Time-dependent number of intramolecular hydrogen bonds of the linker were plotted. (f) Contact frequency of folded protein residues with the linker from atomistic MD simulations. (g) Best-fit curve of CaN linker *E*_tether_ for promoting AID binding to the polymer model using Eq. 10 with *P* = 1.54. The *P*_bound_ values of isolated AID, and of the various CaN linkers are shown in Fig. S10.

We truncated the native CaN linker at the C-terminus to obtain several shorter linker variants (Fig. 6c). Analysis of *R_g_* scaling from Martini CGMD simulations showed that, unlike the MLL and EK linkers, the CaN linkers exhibited different scaling exponents in isolation and in the complex, with *ν* values of 0.464 and 0.501, respectively (Fig. 6d), suggesting interactions between the linker and the folded domains. To verify this, we performed 500-ns all-atom MD simulations of the *N* = 94 linker in isolation and in the complete system. The number of intramolecular hydrogen bonds within the linker was reduced in the complete system compared with the free linker (Fig. 6e), and several residues in the folded domains consistently exhibited significant interactions with the linker (contact frequency *>* 0.45) (Fig. 6f). These data confirm that the linker and the folded domains form interactions; yet such interactions did not alter the disordered nature of the linker, as the linker still adopts primarily coil and bend secondary structures (Fig. S8). The linker-folded domain interactions explain the differing conformational properties of the CaN linker in the complete system versus in isolation.

Despite this difference, the CaN linkers’ *E*_tether_ for promoting AID binding to the catalytic site can still be well fitted to the polymer model via Eq. 10 using *ν* = 0.501. For this CaN fitting, a prefactor *P* = 1.54 was obtained, similar to *P* = 1.47 for the MLL system (Fig. 6g). The fact that *P* is required in both systems suggests that volume exclusion is a universal effect imposed by large folded domains. Interestingly, for both the MLL and CaN systems, the *P* values are close (1.47 versus 1.54), suggesting that, for physiological systems with irregularly shaped but comparably sized folded domains, a similar extent of volume exclusion is expected.

In summary, for the CaN linker, which has a complex amino acid composition, the effective concentration effect can still be described by a volume-exclusion-prefactored polymer model, provided that a scaling exponent *ν* derived from the linker in the context of the complete system is used.

## 4 Discussion

In this study, we propose a method to extract *C*_eff_ directly from unbiased sampling, which provides a structural perspective to understand the tethering function of native linkers in complex systems. Previous *C*_eff_ measurements are generally based on biochemical assays such as NMR, SAXS, and single-molecule FRET [29]; while informative, these methods fall short of providing molecular details. Although structure-based tools such as the ensemble optimization method (EOM) [29] have been proposed to calculate *C*_eff_, they focus only on the linker alone without considering the context within which the linker functions. Linkers in physiological systems are often attached to large scaffolds; moreover, the folded scaffold and the linker can influence each other [15, 58]. Higher-resolution molecular-level characterization is thus needed to uncover the impact of this complexity. Our MD-simulation-based method for studying *C*_eff_ provides a practical approach for this purpose. The tethering effect of linkers and its functional consequence (i.e., binding enhancement of the tethered motif) within the complex environment are first captured by unbiased MD simulations. The defined *E*_tether_ then quantifies the binding enhancement of the tethered motif relative to an untethered one, and we show that *E*_tether_ approximates a normalized effective concentration. In this sense, our unbiased sampling-based method provides atomistic descriptions of *C*_eff_, complementing existing polymer and conformational-ensemble descriptions [19, 29].

Our data suggest that polymer physics remains the primary framework governing linker *C*_eff_ for the two systems studied here. The universality of polymer physics is supported by two lines of evidence. First, for both the MLL and CaN systems, the simulated *E*_tether_ can be fitted by a polymer model despite large differences in linker composition and architecture. Second, within the MLL system, replacing the native linker with an EK linker still recapitulates the linker’s tethering effect. More importantly, for the MLL system, the native linker (*ν* = 0.491, near-ideal) peaks at its natural length *N* = 74, whereas a synthetic EK linker (*ν* = 0.545, more expanded) peaks at *N* = 50. The optimal residue lengths required to achieve maximum *E*_tether_ differ but can be readily explained by their *ν* values, again suggesting the relevance of polymer physics.

We also showed that a prefactor *P*, which accounts for the volume-exclusion effect of the large scaffold, is an indispensable correction to the polymer model for complex systems. This effect is expected, as the presence of a rigid folded scaffold inevitably occupies a fixed spatial volume otherwise accessible to the linkers it bears. Early in 2001, Gargano *et al* [59] first introduced the *P* prefactor into the polymer model as a means to account for this volume-exclusion effect; it was later adopted by Krishnamurthy *et al* in 2007 in their studies of a ligand tethered to carbonic anhydrase through oligo(ethylene glycol) linkers [17]. Our structure-guided *C*_eff_ estimations capture this effect, as *P* values greater than unity naturally emerge from fitting our *E*_tether_ to polymer models in all cases (*P* = 1.47 and 1.54 for the MLL and CaN systems, respectively), indicating a clear volume-exclusion effect. The emergence of *P* in both the MLL and CaN systems shows that the volume-exclusion effect is a universal feature for native linkers attached to large folded domains.

Not only did our data demonstrate the universality of the volume-exclusion effect in real systems, but our simulation-based approach also allowed us to determine the magnitude of this effect. Although pioneering work by Gargano *et al* and Krishnamurthy *et al* recognized the importance of volume exclusion, the value of *P* they used in their work was hypothetical. In the work of Gargano *et al*, *P* = 2 was assumed with the rationale that the presence of the protein (treated as a sphere) occupies one half of the linker’s available space. Krishnamurthy *et al* obtained *P* = 0.12 by fitting experimental values to the polymer model but did not explain its origin (i.e., why a value less than 1 was obtained). This ambiguity underscores the difficulty of determining *P*, given that scaffold domains are often irregularly shaped and cannot be simply treated as either spherically symmetric or hemispherically uniform. In this regard, our simulation-based study of *C*_eff_ solves this problem because MD simulations naturally capture linker-folded domain interactions in a native environment. We obtained quantitative values of *P* from our fitting: *P* = 1.47 for the MLL system and *P* = 1.54 for the CaN system. Both values are smaller than the value of 2 assumed by Gargano *et al*, who treated the scaffold as a sphere occupying one half of the linker’s accessible space. This reflects the more realistic volume-exclusion effect of the irregularly shaped scaffold domains in our two systems. Additionally, the closeness of the two values for MLL and CaN likely reflects the comparable sizes of the folded domains in these two systems, which give rise to a similar extent of volume exclusion.

Besides the baseline polymer model and the universal *P* prefactor, our studies also suggest that specific interactions can affect *C*_eff_, either because of the large size of the tethered motif or because of interactions between the folded domain and the linker. The first category is evidenced by the abnormally high *E*_tether_ of the MLL native linker at short lengths. We showed that the C-site, when restricted to the vicinity of the binding groove, is located within a binding funnel whose bottom corresponds to the native binding pose captured in the crystal structure. Such a binding funnel can exist because the large size of the C-site (around 40 residues) permits it to form specific interactions with the groove. Notably, the short linker lengths we simulated (*N* = 7 and 16) have no real physiological meaning, as naturally occurring MLL does not have these linker lengths; however, they may explain the formation of the ternary complex in PDB 3U88 [30], as in this structure the C-site of MLL with the linker completely deleted can still form a stable complex. We speculate that the existence of such a binding funnel drives the formation of the complex in PDB 3U88. In the CaN system, we successfully captured another specific interaction, namely, the CaN linker’s interaction with the folded domain. Reports of folded domains interfering with the conformational properties of disordered domains through specific interactions are not uncommon [13, 58]. What our findings highlight is that the linker’s rich amino acid composition is a major determinant of such interactions, as the two MLL linker types have no such interactions whereas the CaN linker does.

## 5 Conclusions

In this study, we used molecular dynamics simulations and SPR experiments to investigate the tethering function of naturally occurring long linkers in two complex, physiologically important systems. Our aim was to explore whether the quantitative *C*_eff_ framework, which was largely established using synthetic linker models, is applicable to native systems. We demonstrated that in both systems, the linker’s tethering role in mediating protein-protein interactions can still be described by polymer physics but requires important amendments. As summarized in Fig. 7, we highlight that the volume-exclusion effect arising from the folded domain to which the linkers are attached is an indispensable correction to the basic polymer model for explaining the *C*_eff_ of native linkers. Our simulation-based method provides a practical means to estimate the magnitude of this effect. A second amendment concerns specific interactions–either between the tethered functional site and the folded scaffold (as in the MLL system) or between the linker itself and the folded protein (as in the CaN system)–that affect *C*_eff_. This calls for caution when considering the identity of the tethered motif and for accounting for possible linker-folded domain interactions, especially for linkers with complex compositions. Overall, our simulation-based approach to studying *C*_eff_ in complex systems offers a fresh structural perspective on long-linker function, and our findings provide an updated picture of linker *C*_eff_ function that is particularly useful for the design of real-world biological systems, where similarly complex architectures are often encountered.

**Figure 7:**
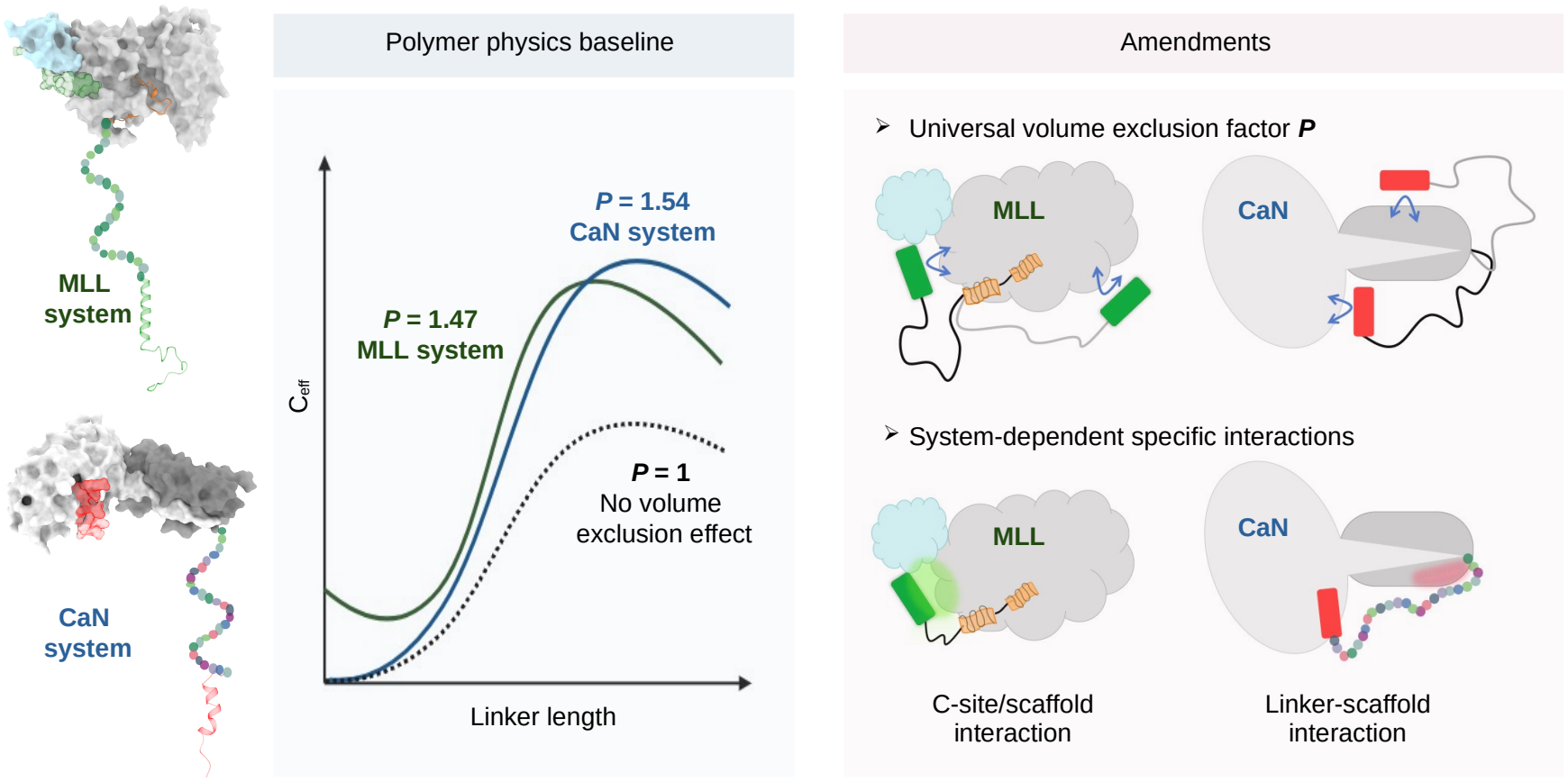
Summary of our findings. We show that, for linkers in complex physiological systems, the tethering effect of functional motifs can still be described by polymer physics, but requires two amendments: (1) a universal volume-exclusion effect arising from the large folded domains, which compress the accessible space of the linker and can be accounted for by the *P* factor; and (2) specific interactions, either between the tethered functional site and the folded scaffold (as in the MLL system) or between the linker itself and the folded protein (as in the CaN system). Overall, our work provides a more comprehensive theoretical framework for understanding the *C*_eff_ effect of linkers in complex physiological systems.

## 6 Data Availability Statement

The analysis and plotting code used in this project is available at

- https://github.com/bsu233/bslab/tree/main/2026LinkerCeff

Simulation trajectories have been deposited in the publicly available Zenodo repository at

- https://zenodo.org/records/23551025

## 7 Author Contributions

Jiahuan Song conducted the molecular dynamics (MD) simulations, analyzed the data, and wrote the manuscript. Yinghao Guo performed the protein expression and SPR analysis and wrote the manuscript. Peiying Wang, Zhibin Han, Yiyu Wang, and Lin Gan assisted with data collection by providing software or methodological support. Manjie Zhang and Jian Ma provided funding and resource support, co-supervised the project, validated the results, and reviewed the manuscript. Bin Sun conceived the project, provided funding support, supervised the project, validated the analysis, and reviewed and edited the manuscript. All authors read and approved the final manuscript.

## 8 Acknowledgements

Research reported in this work was supported by the National Natural Science Foundation of China (32501103), Natural Science Foundation of Heilongjiang Province (PL2024B022), and China Postdoctoral Science Foundation (2023M730827). We acknowledge the use of the DeepSeek web portal for language polishing, including spelling checks and readability improvements, and we re-checked the AI output to ensure accuracy.

## Supplementary Information (SI)

**Table S1:** Molecular dynamics simulations performed in the MLL–Menin–LEDGF ternary complex study. AA stands for all-atom MD simulations and CG stands for Martini 3.0-based coarse-grained MD simulations.

| **Simulation Types** | **Cases** | **AA/CG model** | **Simulation Length** |
|---|---|---|---|
| **Conventional MD** | Ternary complex (MLL noIDR) | AA (Amber20) | 1 *μ*s × 3 |
|  | Ternary complex (MLL withIDR) | AA | 1 *μ*s × 3 |
|  | Isolation (MLL withIDR) | AA | 1 *μ*s × 3 |
|  | S1 (MLL noIDR) - (fixMBM1 unfixMBM2) | CG (Gromacs 2022.5) | 5 *μ*s × 10 |
|  | S3 (MLL withIDR) - (fixMBM1 unfixMBM2) | CG | 5 *μ*s × 10 |
|  | Linker7/S2 (MLL noIDR) - (fixMBM1 fixMBM2) | CG | 5 *μ*s × 10 |
|  | Linker74/S4 (MLL withIDR) - (fixMBM1 fixMBM2) | CG | 5 *μ*s × 10 |
|  | Untethered Ternary | CG | 5 *μ*s × 9 |
|  | Linker16 Ternary (Native) - (fixMBM1/2) | CG | 5 *μ*s × 10 |
|  | Linker25 Ternary (Native) - (fixMBM1/2) | CG | 5 *μ*s × 10 |
|  | Linker40 Ternary (Native) - (fixMBM1/2) | CG | 5 *μ*s × 10 |
|  | Linker50 Ternary (Native) - (fixMBM1/2) | CG | 5 *μ*s × 10 |
|  | Linker60 Ternary (Native) - (fixMBM1/2) | CG | 5 *μ*s × 10 |
|  | Linker84 Ternary (Native) - (fixMBM1/2) | CG | 5 *μ*s × 10 |
|  | Linker94 Ternary (Native) - (fixMBM1/2) | CG | 5 *μ*s × 10 |
|  | Linker7 Isolation (Native) - (fixMBM1/2) | CG | 5 *μ*s × 3 |
|  | Linker16 Isolation (Native) - (fixMBM1/2) | CG | 5 *μ*s × 3 |
|  | Linker25 Isolation (Native) - (fixMBM1/2) | CG | 5 *μ*s × 3 |
|  | Linker40 Isolation (Native) - (fixMBM1/2) | CG | 5 *μ*s × 3 |
|  | Linker50 Isolation (Native) - (fixMBM1/2) | CG | 5 *μ*s × 3 |
|  | Linker60 Isolation (Native) - (fixMBM1/2) | CG | 5 *μ*s × 3 |
|  | Linker74 Isolation (Native) - (fixMBM1/2) | CG | 5 *μ*s × 3 |
|  | Linker84 Isolation (Native) - (fixMBM1/2) | CG | 5 *μ*s × 3 |
|  | Linker94 Isolation (Native) - (fixMBM1/2) | CG | 5 *μ*s × 3 |
|  | Linker25 Ternary (EK) - (fixMBM1/2) | CG | 5 *μ*s × 5 |
|  | Linker40 Ternary (EK) - (fixMBM1/2) | CG | 5 *μ*s × 5 |
|  | Linker50 Ternary (EK) - (fixMBM1/2) | CG | 5 *μ*s × 5 |
|  | Linker60 Ternary (EK) - (fixMBM1/2) | CG | 5 *μ*s × 5 |
|  | Linker74 Ternary (EK) - (fixMBM1/2) | CG | 5 *μ*s × 5 |
|  | Linker84 Ternary (EK) - (fixMBM1/2) | CG | 5 *μ*s × 5 |
|  | Linker94 Ternary (EK) - (fixMBM1/2) | CG | 5 *μ*s × 5 |
|  | Linker25 Isolation (EK) - (fixMBM1/2) | CG | 5 *μ*s × 3 |
|  | Linker40 Isolation (EK) - (fixMBM1/2) | CG | 5 *μ*s × 3 |
|  | Linker50 Isolation (EK) - (fixMBM1/2) | CG | 5 *μ*s × 3 |
|  | Linker60 Isolation (EK) - (fixMBM1/2) | CG | 5 *μ*s × 3 |
|  | Linker74 Isolation (EK) - (fixMBM1/2) | CG | 5 *μ*s × 3 |
|  | Linker84 Isolation (EK) - (fixMBM1/2) | CG | 5 *μ*s × 3 |
|  | Linker94 Isolation (EK) - (fixMBM1/2) | CG | 5 *μ*s × 3 |
| **Volume-based WT-MetaD** | Linker7 Ternary (Native) | AA (Gromacs 2022.5) | 0.5 *μ*s ×3 |

**Table S2:**
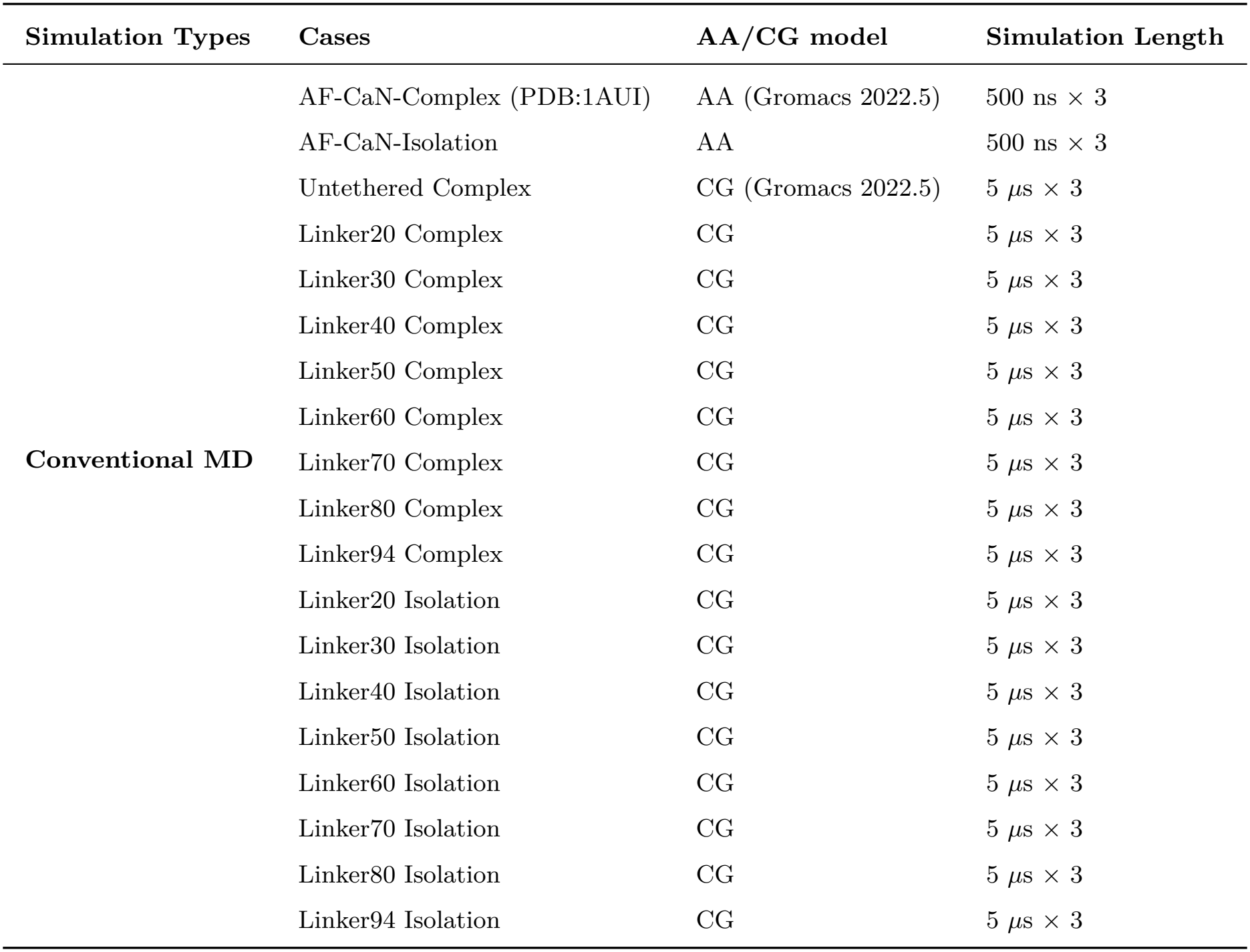
Molecular dynamics simulations performed in the CaN project study.

| **Simulation Types** | **Cases** | **AA/CG model** | **Simulation Length** |
|---|---|---|---|
| **Conventional MD** | AF-CaN-Complex (PDB:1AUI) | AA (Gromacs 2022.5) | 500 ns × 3 |
|  | AF-CaN-Isolation | AA | 500 ns × 3 |
|  | Untethered Complex | CG (Gromacs 2022.5) | 5 µs × 3 |
|  | Linker20 Complex | CG | 5 µs × 3 |
|  | Linker30 Complex | CG | 5 µs × 3 |
|  | Linker40 Complex | CG | 5 µs × 3 |
|  | Linker50 Complex | CG | 5 µs × 3 |
|  | Linker60 Complex | CG | 5 µs × 3 |
|  | Linker70 Complex | CG | 5 µs × 3 |
|  | Linker80 Complex | CG | 5 µs × 3 |
|  | Linker94 Complex | CG | 5 µs × 3 |
|  | Linker20 Isolation | CG | 5 µs × 3 |
|  | Linker30 Isolation | CG | 5 µs × 3 |
|  | Linker40 Isolation | CG | 5 µs × 3 |
|  | Linker50 Isolation | CG | 5 µs × 3 |
|  | Linker60 Isolation | CG | 5 µs × 3 |
|  | Linker70 Isolation | CG | 5 µs × 3 |
|  | Linker80 Isolation | CG | 5 µs × 3 |
|  | Linker94 Isolation | CG | 5 µs × 3 |

**Figure S1:**
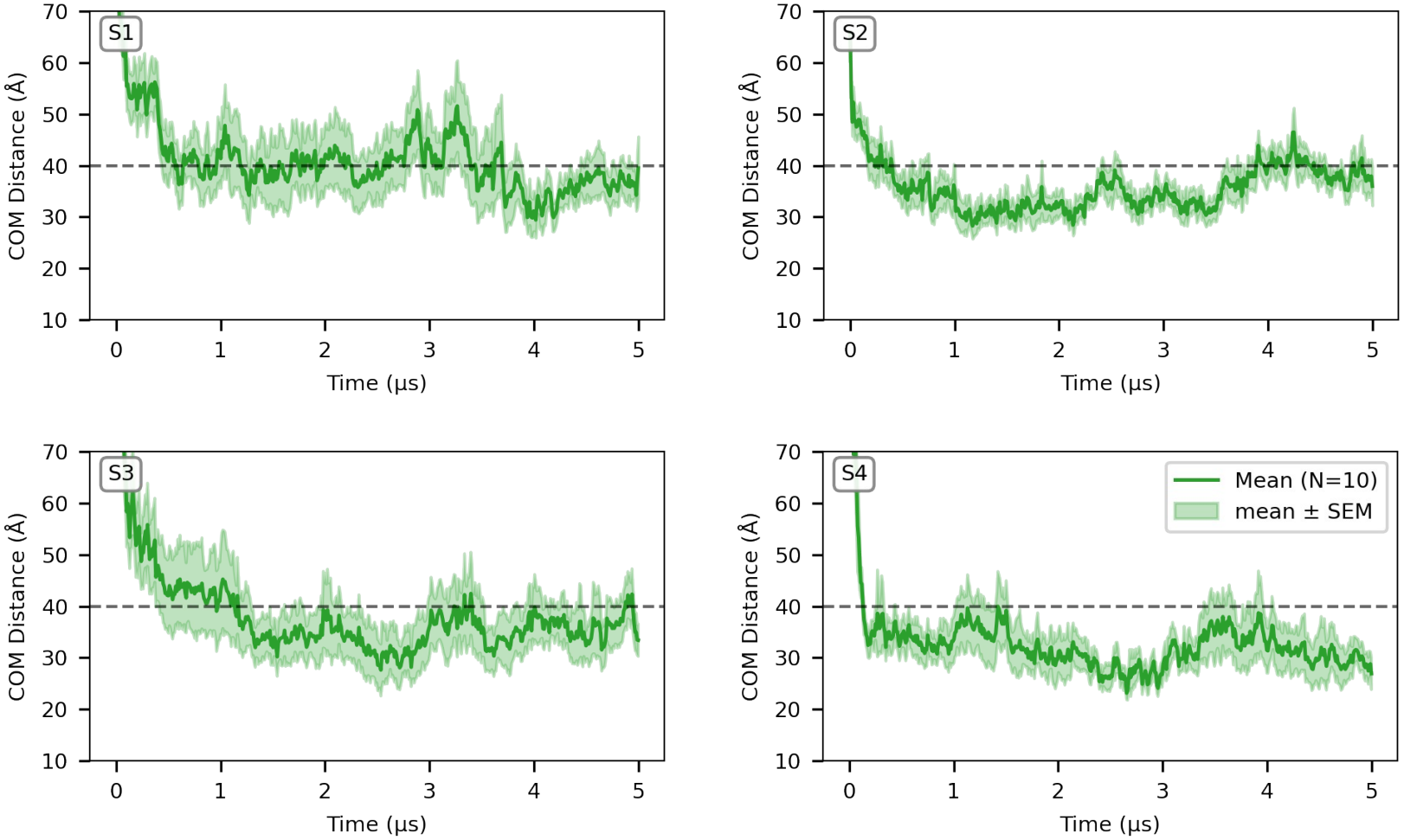
Time-dependent distance between the COM of the MLL C-site and the predefined groove at the Menin interface. Shaded areas represent the mean ± standard error. A dashed line indicating 40 Å is drawn to aid interpretation.

**Figure S2:**
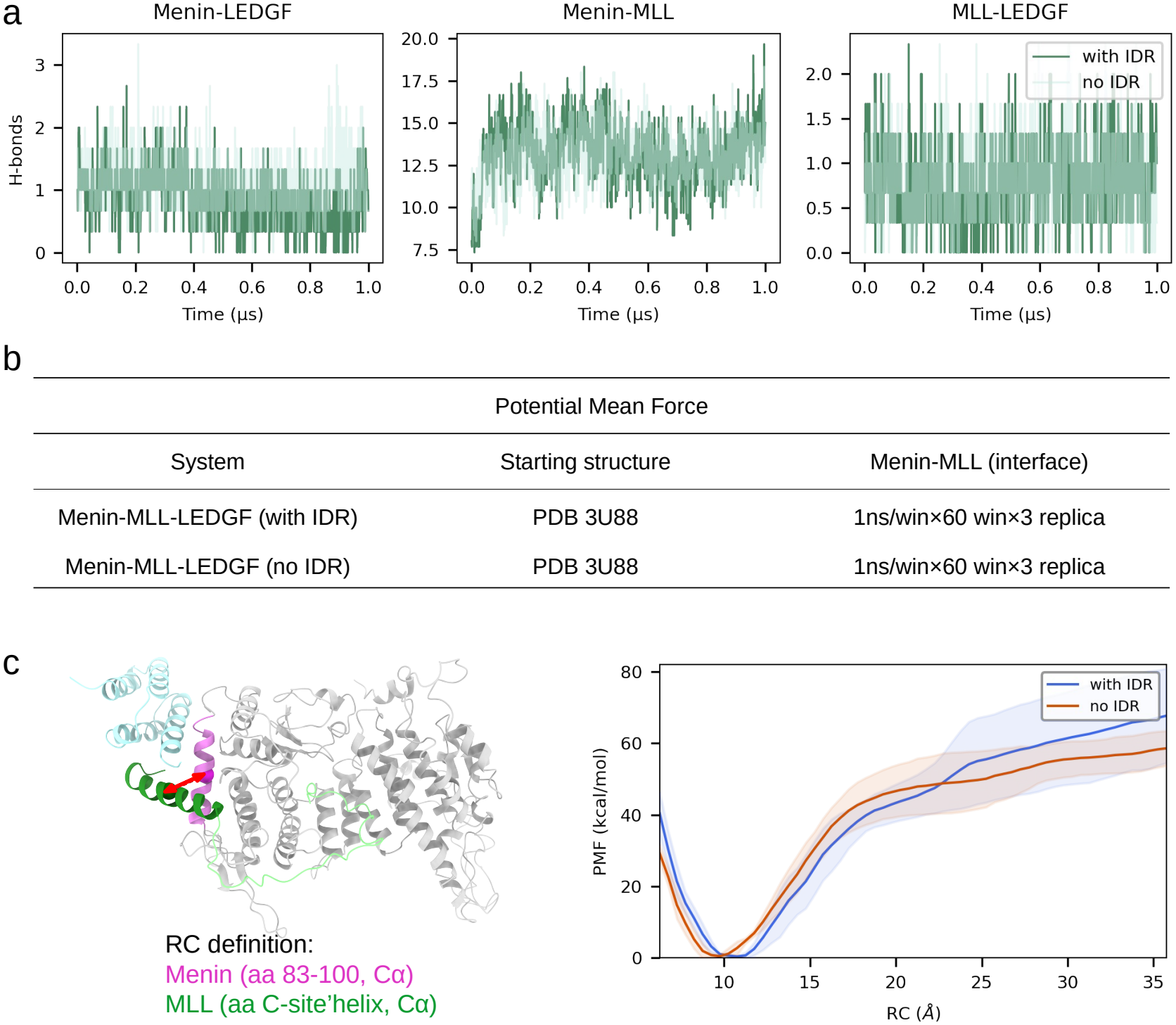
Effects of the MLL native *N* = 74 linker on the binding stability of the C-site in the bound state. Starting from the prepared PDB 3U88, two systems were prepared: one with the *N* = 74 linker between MBM2 and the C-site added (named "with IDR") and one without this linker (named "no IDR"). (a) Time-dependent intermolecular hydrogen bonds between Menin and LEDGF, between Menin and MLL, and between LEDGF and MLL, sampled from atomistic MD. The with-IDR and no-IDR curves almost overlap for all three intermolecular pairs, suggesting that the long *N* = 74 linker has negligible impact on the bound-state structure. (b) Umbrella-sampling-based potential of mean force (PMF) calculations to study the dissociation of the C-site from the groove, with and without the IDR. The starting structures are the end-state MD simulations from panel (a). (c) Average PMF curves from three independent umbrella samplings are shown, with shaded areas showing the standard deviation. The with-IDR and no-IDR cases show largely overlapping PMF curves, suggesting comparable stability of the C-site in the predefined groove.

**Figure S3:**
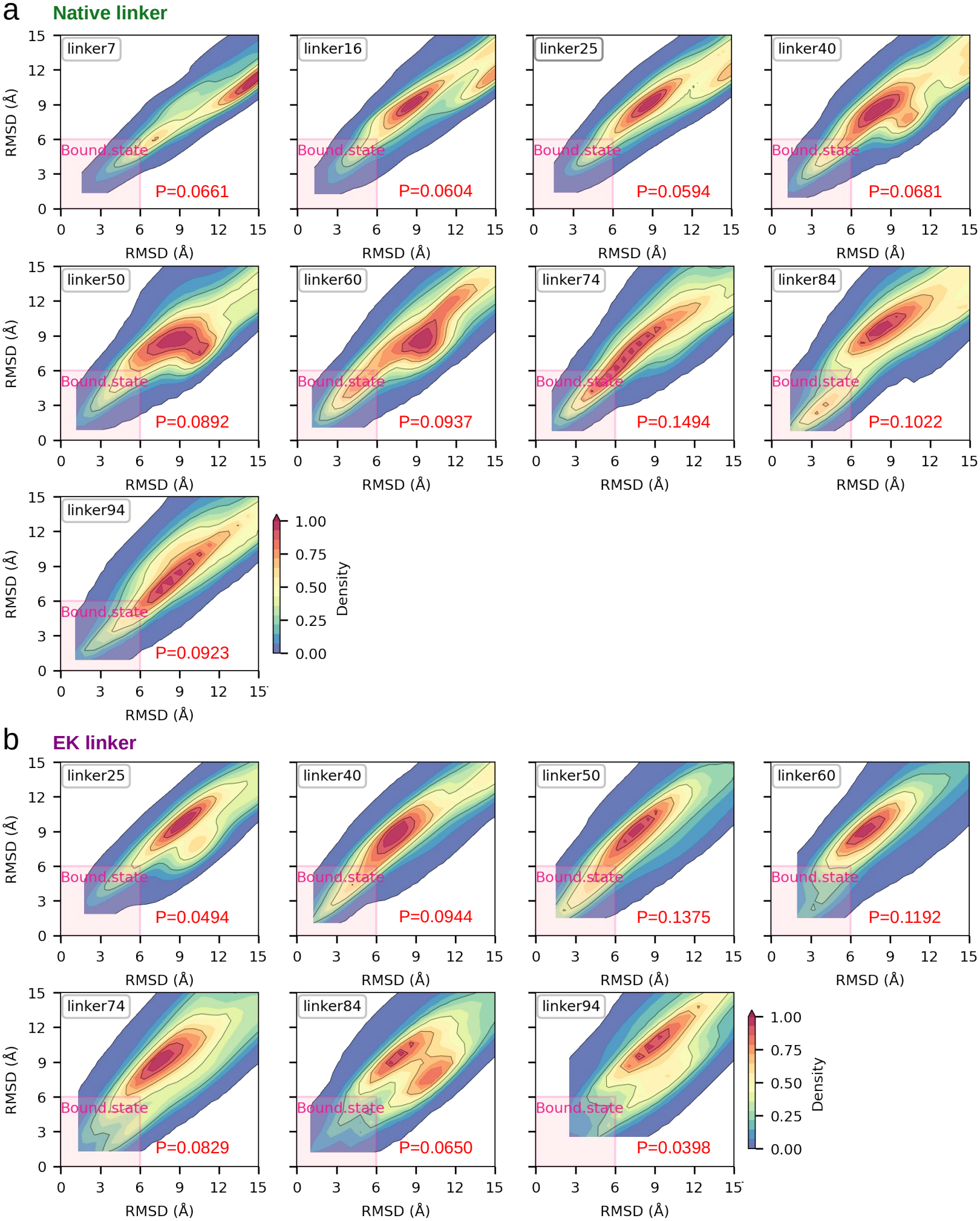
For the MLL–Menin–LEDGF ternary complex, for each studied linker length, the 2D RMSD landscape of the tethered C-site binding to the groove and the corresponding *P*_bound_ value are shown. The values shown are based on accumulated trajectories for each linker length: (a) native MLL linkers (from *N* = 7 to 94) and (b) synthetic EK linkers (from *N* = 25 to 94).

**Figure S4:**
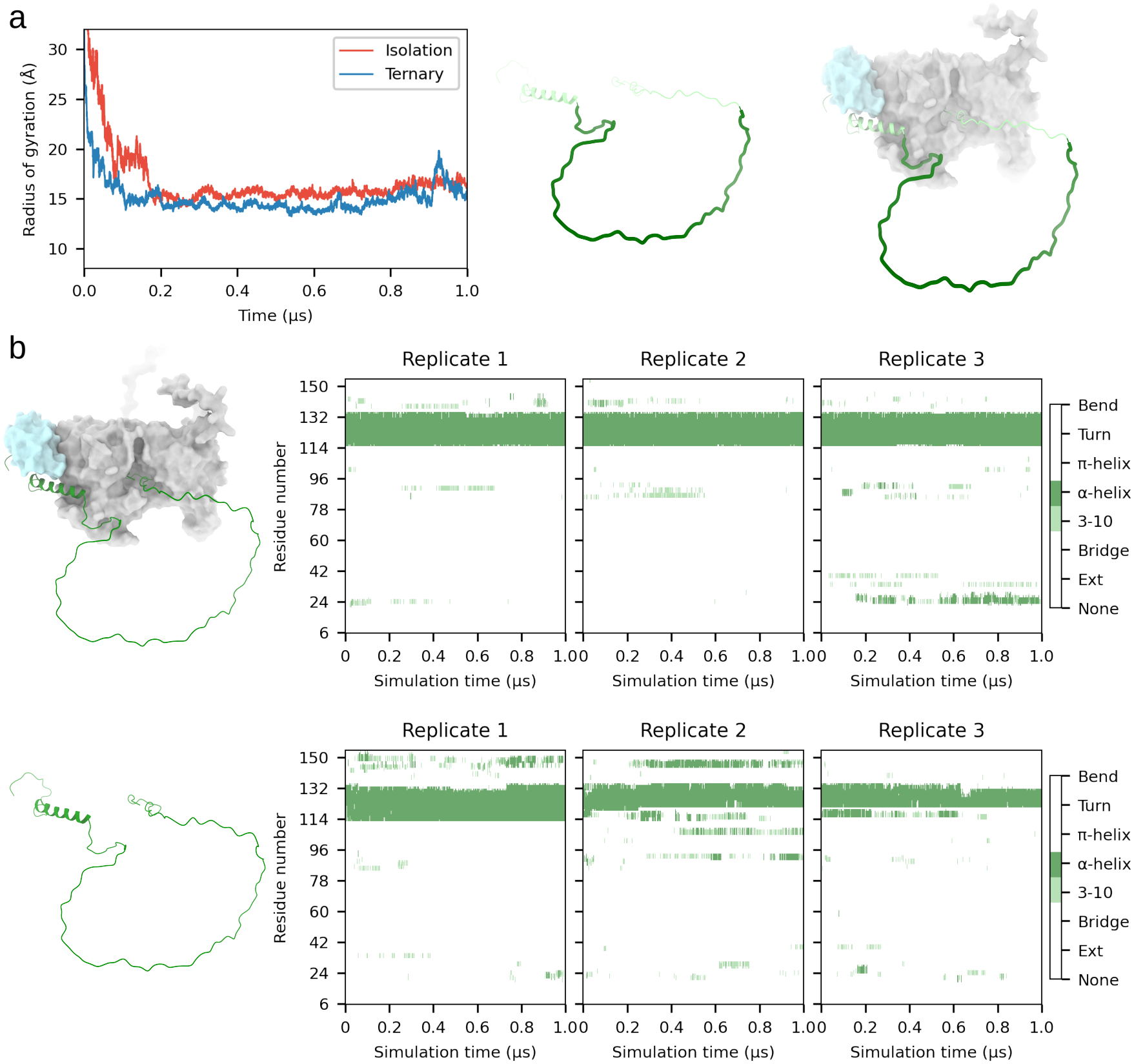
Atomistic MD of the *N* = 74 linker in isolation, and within the ternary complex. (a) The radius of gyration of the MLL linker in the isolated state and ternary complex as a function of simulation time. Representative conformations are shown on the right. (b) Secondary structure analysis of the MLL in ternary state and in isolation, based on 1*µ*s long atomistic MD trajectory.

**Figure S5:**
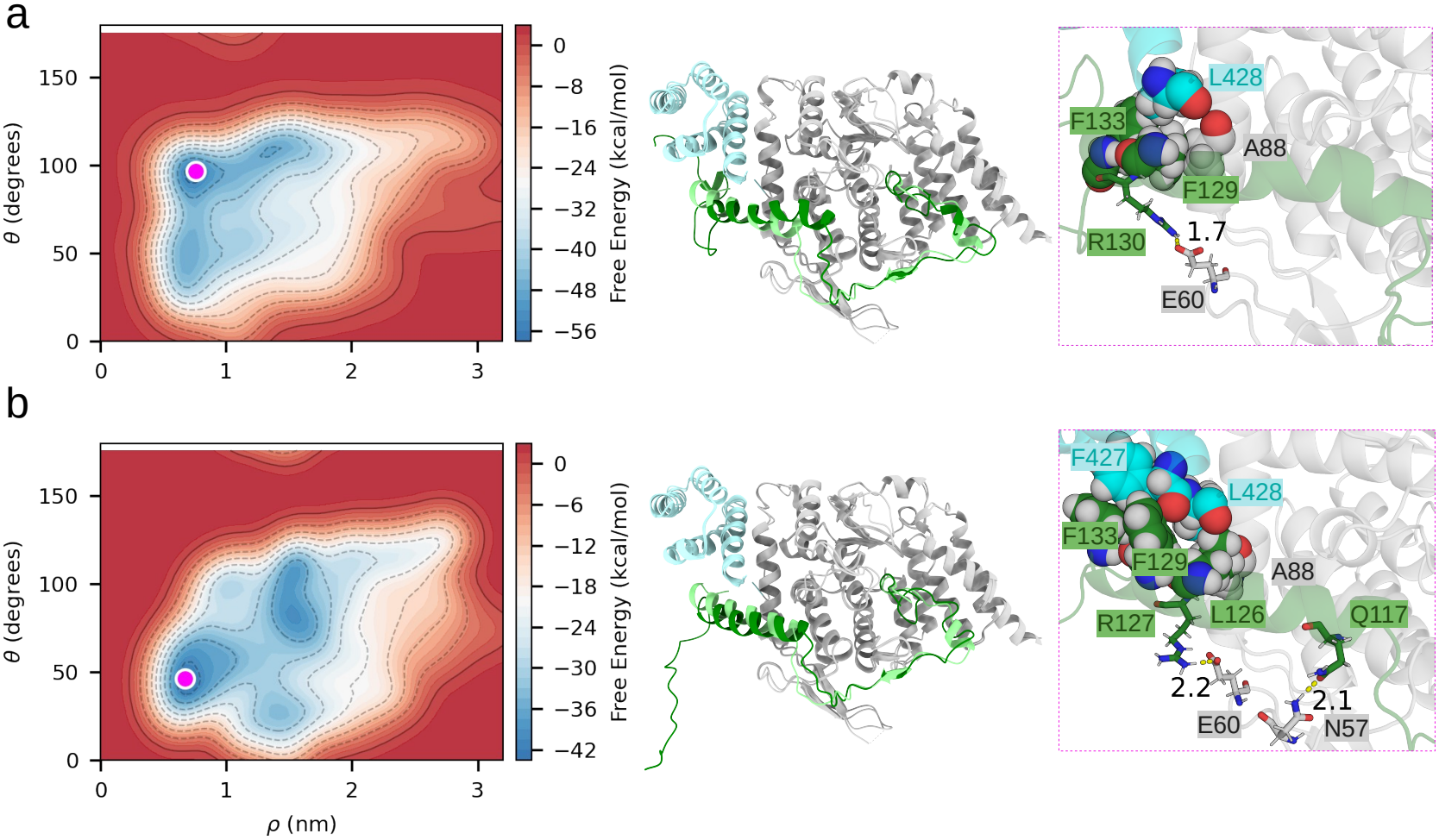
Slices of the two-dimensional landscape in the *θ*–*ρ* plane at fixed *ϕ* = *−*80*^◦^* from runs 2 and 3 of the volume-based WT-MetaD are shown. The magenta dot depicts the lowest-energy state, and the overlap of these states with PDB 3U88 is shown alongside. Key Menin and LEDGF residues that interact with the C-site in the lowest-energy state are shown as sticks and spheres.

### S0.1 Fitting Martini CGMD sampled *R_g_* to polymer model

For a self-avoiding chain, the radius of gyration (*R_g_*) scales with the number of bonds (*N*) following *R_g_* = ρ_0_*N^ν^* [55], and more specifically:

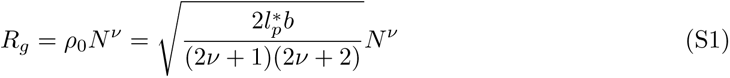

where *b* (in nm) is the distance between two Cα-atoms, and 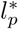 is the persistence length and we used a fixed value of 0.35 nm in our fitting [55].

**Figure S6:**
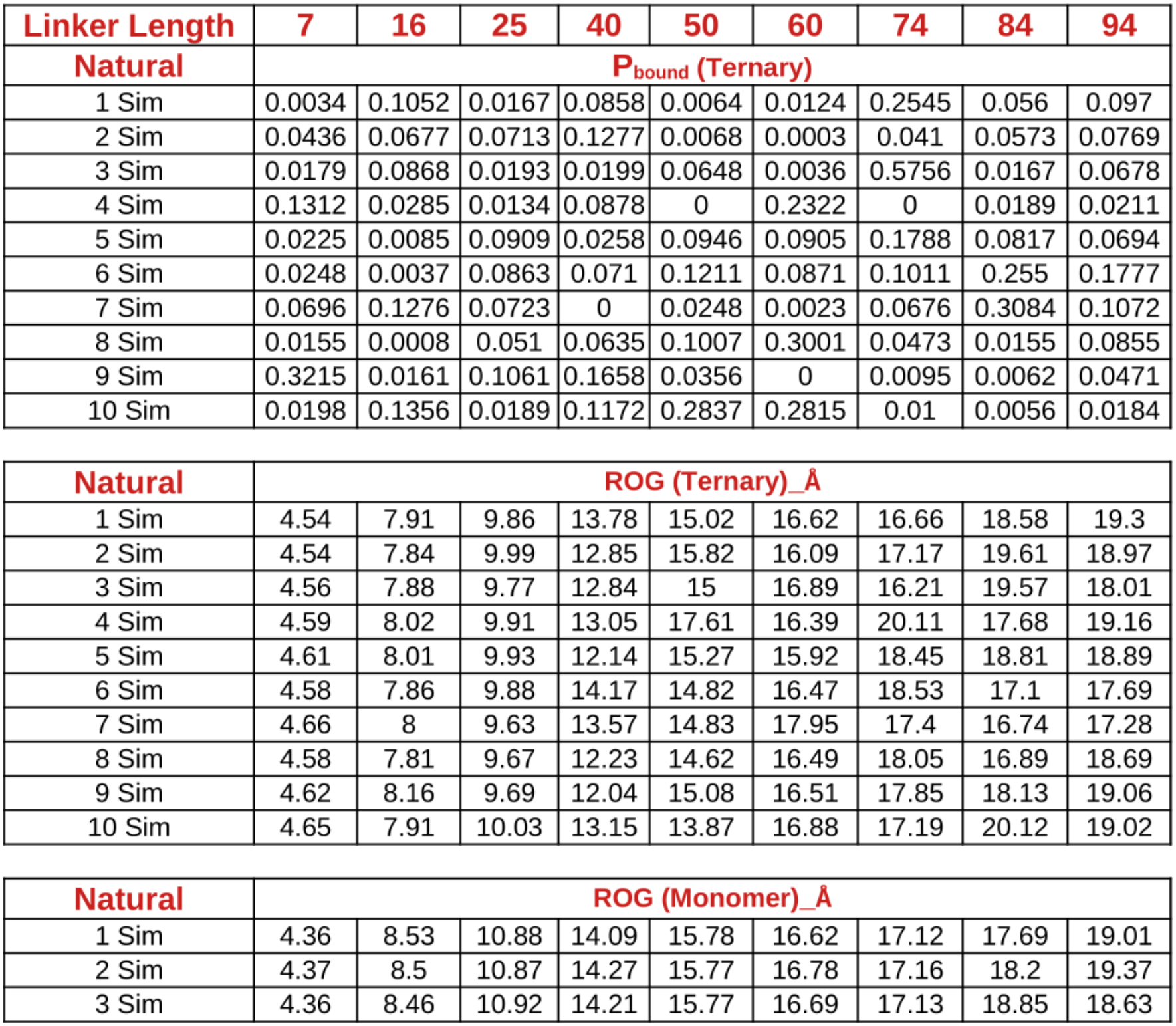
For native MLL linkers, the Martini CGMD-sampled *R_g_* values for linkers with *N* = 7 to 94 in the MLL–Menin–LEDGF ternary complex (**"ROG(Ternary)"**) and in isolation (**"ROG(Monomer)"**) are reported. These *R_g_* values are reported in angstroms (Å). The *P*_bound_ values for the linkers in the ternary complex, calculated following Eq. 1 in the Methods section, are also reported.

**Figure S7:**
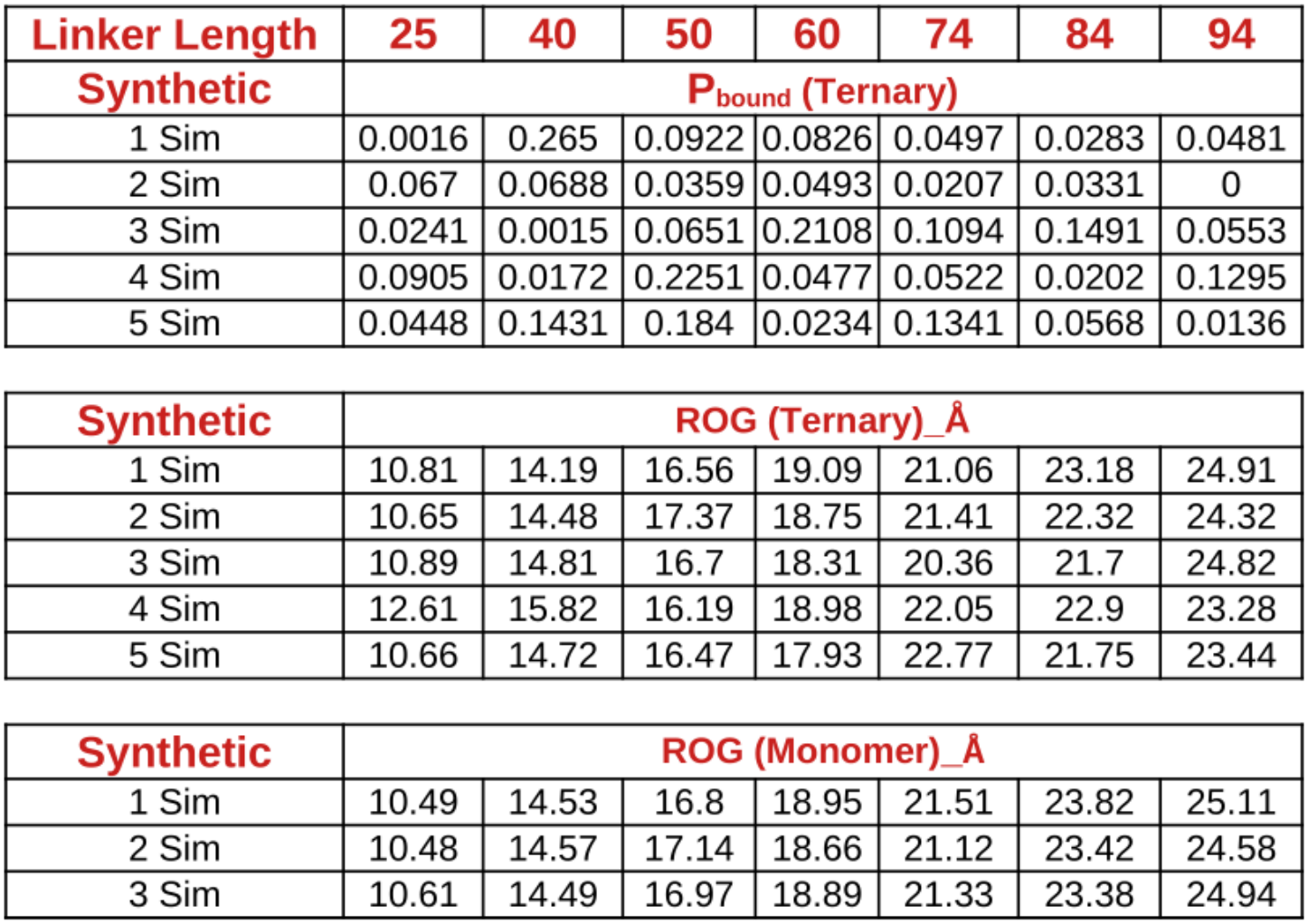
For synthetic EK linkers that substitute native MLL linkers, the Martini CGMD-sampled *R_g_* values for linkers with *N* = 25 to 94 in the MLL–Menin–LEDGF ternary complex (**"ROG(Ternary)"**) and in isolation (**"ROG(Monomer)"**) are reported. These *R_g_* values are reported in angstroms (Å). The *P*_bound_ values for the linkers in the ternary complex, calculated following Eq. 1 in the Methods section, are also reported.

**Figure S8:**
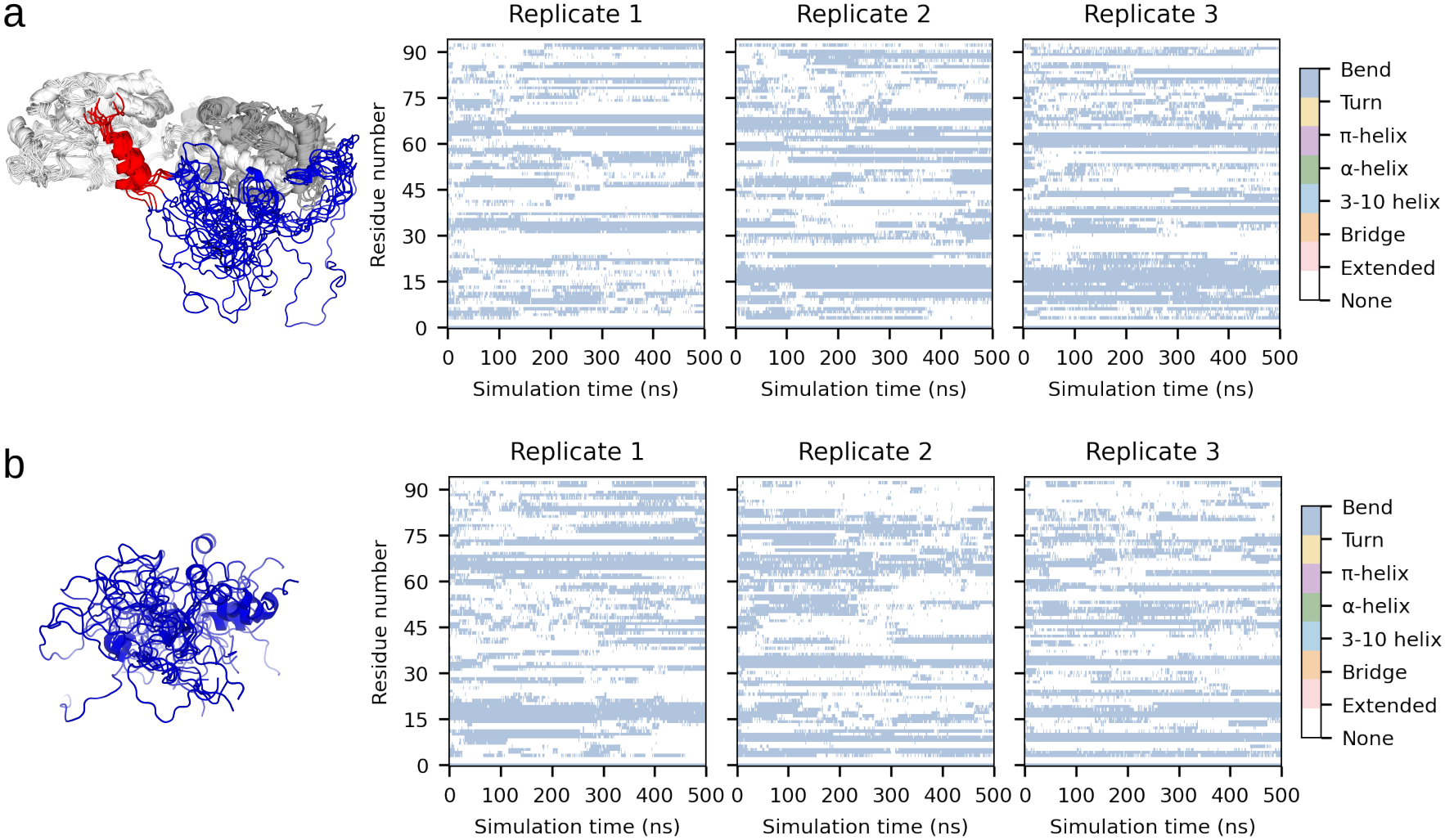
Atomistic MD of the native *N* = 94 linker from the CaN system, within the complex (a) and in isolation (b). The time-dependent secondary structure analysis is plotted, showing that, in both cases, the *N* = 94 linker adopts primarily coil and bend structures, providing evidence of its disordered nature.

**Figure S9:**
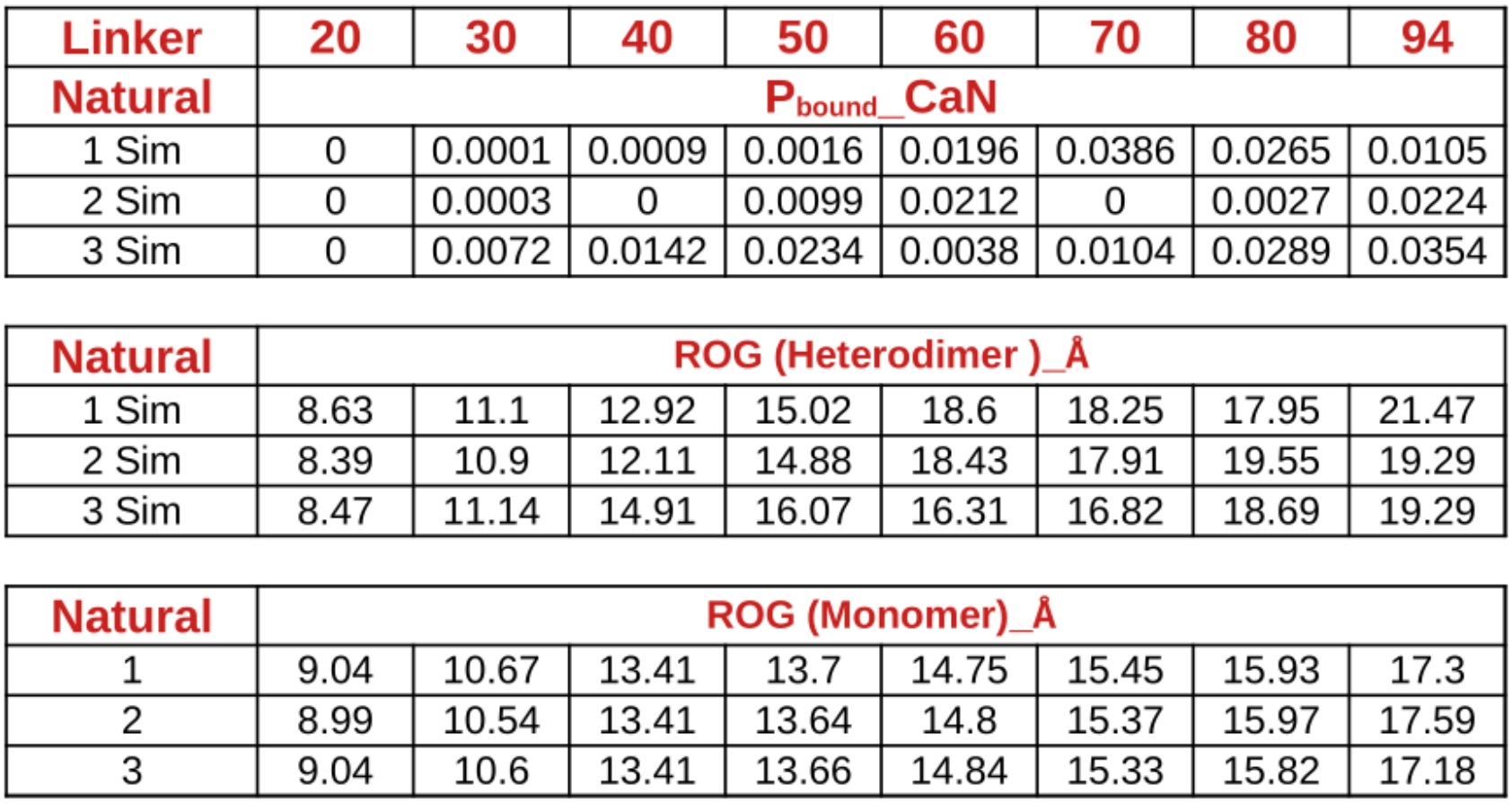
For CaN linkers, the Martini CGMD-sampled *R_g_* values for linkers with *N* = 20 to 94 in the CaN complete system (**"ROG(Heterodimer)"**) and in isolation (**"ROG(Monomer)"**) are reported. These *R_g_* values are reported in angstroms (Å). The *P*_bound_ values for the linkers in CaN complete system, calculated following Eq. 1 in the Methods section, are also reported.

**Figure S10:**
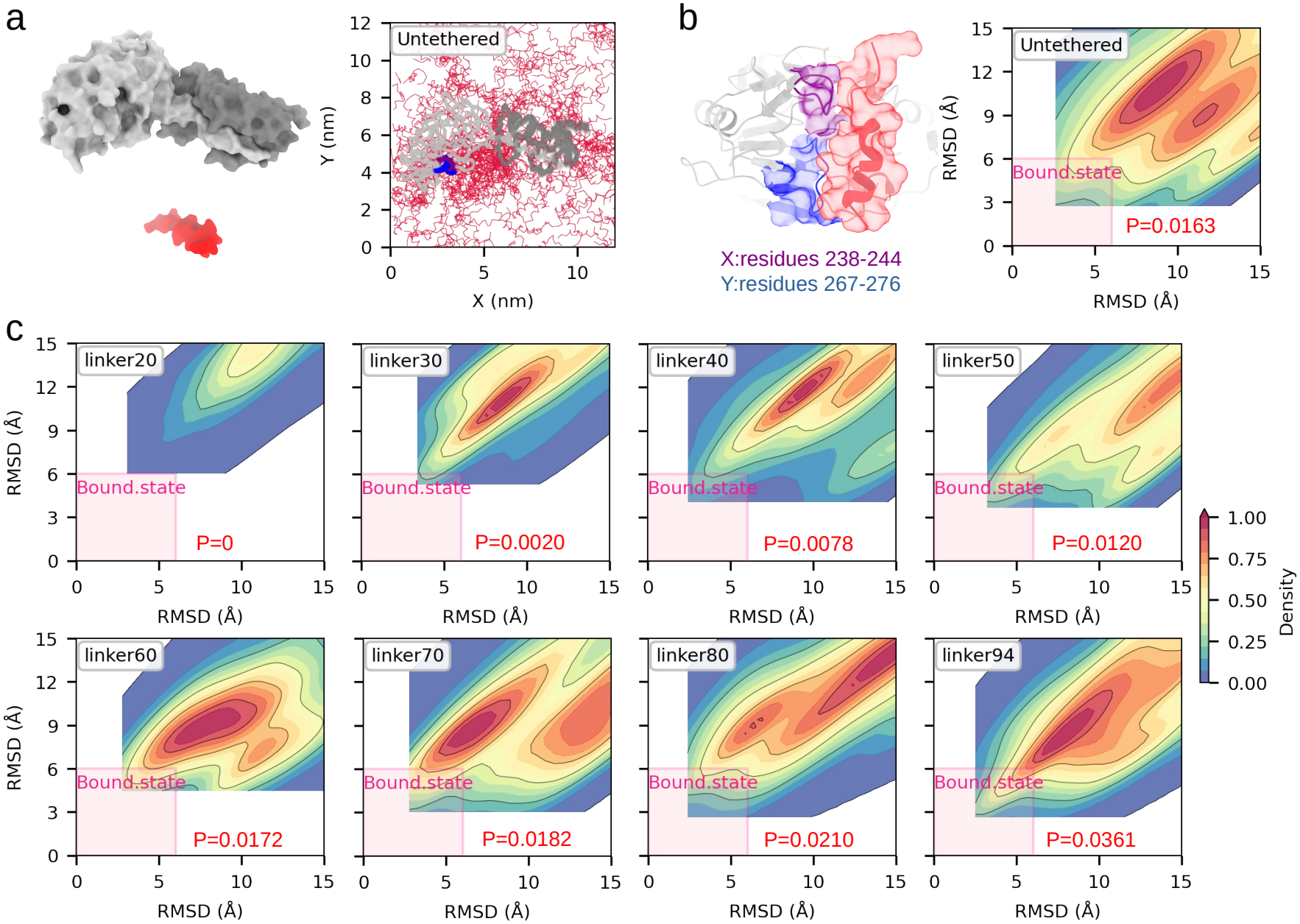
For the CaN system, (a) the isolated AID (colored red) was initially placed *>* 40 Å away from the catalytic site, followed by Martini CGMD sampling. The sampled AID configurations were then projected onto the *x*–*y* plane after aligning the folded domain. The catalytic sites are marked in blue and purple, respectively, corresponding to the two sets of residue coordinates selected for the 2D RMSD axes in (b). (b) Selection of two sets of residues from the catalytic site against which to calculate the 2D RMSD landscape. The RMSD of sampled AID configurations relative to the AID configuration bound to residues 238–244 in PDB 1AUI was used as the *x*-axis. The 2D landscape of the isolated AID is shown, and the capturing region for calculating *P*_bound_ is 0–6 Å *×* 0–6 Å. The landscape and *P*_bound_ are based on accumulated trajectories. (c) Data for CaN linkers of different lengths (*N* = 20 to 94).

## References

[1] Robin van der Lee, Marija Buljan, Benjamin Lang, Robert J. Weatheritt, Gary W. Daughdrill, A. Keith Dunker, Monika Fuxreiter, Julian Gough, Joerg Gsponer, David T. Jones, Philip M. Kim, Richard W. Kriwacki, Christopher J. Oldfield, Rohit V. Pappu, Peter Tompa, Vladimir N. Uversky, Peter E. Wright, and M. Madan Babu. “Classification of Intrinsically Disordered Regions and Proteins”. Chemical Reviews 114 (2014), 6589–6631.

[2] Jeffrey M. Lotthammer, Garrett M. Ginell, Daniel Griffith, Ryan J. Emenecker, and Alex S. Holehouse. “Direct prediction of intrinsically disordered protein conformational properties from sequence”. Nature Methods 21 (2024), 465–476.

[3] Anuradha Mittal, Alex S. Holehouse, Megan C. Cohan, and Rohit V. Pappu. “Sequence-to-Conformation Relationships of Disordered Regions Tethered to Folded Domains of Proteins”. Journal of Molecular Biology 430 (2018). Intrinsically Disordered Proteins, 2403–2421.

[4] Benjamin Schuler. “Interaction dynamics of disordered proteins from single-molecule spectroscopy”. Biophysical Journal 122 (2023), 453a.

[5] T Ehm, H Shinar, S Meir, A Sekhon, V Sethi, I L Morgan, G Rahamim, O A Saleh, and R Beck. “Intrinsically disordered proteins at the nano-scale”. Nano Futures 5 (2021), 022501.

[6] Peter E. Wright and H. Jane Dyson. “Intrinsically disordered proteins in cellular signalling and regulation”. Nature Reviews Molecular Cell Biology 16 (2015), 18–29.

[7] Micha Kornreich, Ram Avinery, Eti Malka-Gibor, Adi Laser-Azogui, and Roy Beck. “Order and disorder in intermediate filament proteins”. FEBS Letters 589 (2015). Dynamics, flexibility, and intrinsic disorder in protein assemblies, 2464–2476.

[8] A. Keith Dunker, J. David Lawson, Celeste J Brown, Ryan M Williams, Pedro Romero, Jeong S Oh, Christopher J Oldfield, Andrew M Campen, Catherine M Ratliff, Kerry W Hipps, Juan Ausio, Mark S Nissen, Raymond Reeves, ChulHee Kang, Charles R Kissinger, Robert W Bailey, Michael D Griswold, Wah Chiu, Ethan C Garner, and Zoran Obradovic. “Intrinsically disordered protein”. Journal of Molecular Graphics and Modelling 19 (2001), 26–59.

[9] David Van Valen, Mikko Haataja, and Rob Phillips. “Biochemistry on a Leash: The Roles of Tether Length and Geometry in Signal Integration Proteins”. Biophysical Journal 96 (2009), 1275–1292.

[10] L.C. Timpe and L. Peller. “A random flight chain model for the tether of the Shaker K+ channel inactivation domain”. Biophysical Journal 69 (1995), 2415–2418.

[11] Xiaoying Chen, Jennica L. Zaro, and Wei-Chiang Shen. “Fusion protein linkers: Property, design and functionality”. Advanced Drug Delivery Reviews 65 (2013), 1357–1369.

[12] Miloš T. Ivanović, Andrea Holla, Mark F. Nüesch, Valentin von Roten, Benjamin Schuler, and Robert B. Best. “Dynamical Buffering of Reconfiguration Dynamics in Intrinsically Disordered Proteins”. JACS Au 6 (2026), 1900–1913.

[13] Alex S. Holehouse and Birthe B. Kragelund. “The molecular basis for cellular function of intrinsically disordered protein regions”. Nature Reviews Molecular Cell Biology ().

[14] Tamas Lazar, Acadia Connor, Charles F. DeLisle, Virginia Burger, and Peter Tompa. “Targeting protein disorder: the next hurdle in drug discovery”. Nature Reviews Drug Discovery 24 (2025), 743–763.

[15] Julie D. Forman-Kay and Tanja Mittag. “From Sequence and Forces to Structure, Function, and Evolution of Intrinsically Disordered Proteins”. Structure 21 (2013), 1492–1499.

[16] Magnus Kjaergaard, Juliana Glavina, and Lucia Beatriz Chemes. “Chapter Six - Predicting the effect of disordered linkers on effective concentrations and avidity with the “Ceff calculator” app”. Linkers in Biomacromolecules. Ed. by Maarten Merkx. Vol. 647. Methods in Enzymology. Academic Press, 2021, 145–171.

[17] Vijay M Krishnamurthy, Vincent Semetey, Paul J Bracher, Nan Shen, and George M Whitesides. “Dependence of Effective Molarity on Linker Length for an Intramolecular ProteinLigand System”. Journal of the American Chemical Society 129 (2007), 1312–1320.

[18] “Balls and Chains—A Mesoscopic Approach to Tethered Protein Domains”. Biophysical Journal 91 (2006), 2383–2392.

[19] Charlotte S. Sørensen and Magnus Kjaergaard. “Effective concentrations enforced by intrinsically disordered linkers are governed by polymer physics”. Proceedings of the National Academy of Sciences 116 (2019), 23124–23131.

[20] Elena Papaleo, Giorgio Saladino, Matteo Lambrughi, Kresten Lindorff-Larsen, Francesco Luigi Gervasio, and Ruth Nussinov. “The Role of Protein Loops and Linkers in Conformational Dynamics and Allostery”. Chemical Reviews 116 (2016), 6391–6423.

[21] Martijn van Rosmalen, Mike Krom, and Maarten Merkx. “Tuning the Flexibility of Glycine-Serine Linkers To Allow Rational Design of Multidomain Proteins”. Biochemistry 56 (2017), 6565–6574.

[22] Albert H. Mao, Nicholas Lyle, and Rohit V. Pappu. “Describing sequence-ensemble relationships for intrinsically disordered proteins.” The Biochemical journal 449 2 (2013), 307–18.

[23] Andrea Holla, Erik W. Martin, Thomas Dannenhoffer-Lafage, Kiersten M. Ruff, Sebastian L. B. König, Mark F. Nüesch, Aritra Chowdhury, John M. Louis, Andrea Soranno, Daniel Nettels, Rohit V. Pappu, Robert B. Best, Tanja Mittag, and Benjamin Schuler. “Identifying Sequence Effects on Chain Dimensions of Disordered Proteins by Integrating Experiments and Simulations”. JACS Au 4 (2024), 4729–4743.

[24] Jhullian J. Alston, Garrett M. Ginell, Andrea Soranno, and Alex S. Holehouse. “The Analytical Flory Random Coil Is a Simple-to-Use Reference Model for Unfolded and Disordered Proteins”. The Journal of Physical Chemistry B 127 (2023). PMID: 37200094, 4746–4760.

[25] Joshua A. Riback, Micayla A. Bowman, Adam M. Zmyslowski, Catherine R. Knoverek, John M. Jumper, James R. Hinshaw, Emily B. Kaye, Karl F. Freed, Patricia L. Clark, and Tobin R. Sosnick. “Innovative scattering analysis shows that hydrophobic disordered proteins are expanded in water”. Science 358 (2017), 238–241.

[26] Mateusz Dyla, Nicolás S. González Foutel, Daniel E. Otzen, and Magnus Kjaergaard. “The optimal docking strength for reversibly tethered kinases”. Proceedings of the National Academy of Sciences 119 (2022), e2203098119.

[27] Wade Borcherds, Andreas Becker, Lihong Chen, Jiandong Chen, Lucía B. Chemes, and Gary W. Daughdrill. “Optimal Affinity Enhancement by a Conserved Flexible Linker Controls p53 Mimicry in MdmX”. Biophysical Journal 112 (2017), 2038–2042.

[28] Mateusz Dyla and Magnus Kjaergaard. “Intrinsically disordered linkers control tethered kinases via effective concentration”. Proceedings of the National Academy of Sciences 117 (2020), 21413–21419.

[29] Magnus Kjaergaard. “Estimation of effective concentrations enforced by complex linker architectures from conformational ensembles”. Biochemistry 61 (2022), 171–182.

[30] Jing Huang, Buddha Gurung, Bingbing Wan, Smita Matkar, Natalia A Veniaminova, Ke Wan, Juanita L Merchant, Xianxin Hua, and Ming Lei. “The same pocket in menin binds both MLL and JUND but has opposite effects on transcription”. en. Nature 482 (2012), 542–546.

[31] Ghayas C. Issa, Farhad Ravandi, Courtney D. DiNardo, Elias Jabbour, Hagop M. Kantarjian, and Michael Andreeff. “Therapeutic implications of menin inhibition in acute leukemias”. Leukemia 35 (2021), 2482–2495.

[32] Claude B. Klee, Hao Ren, and Xutong Wang. “Regulation of the Calmodulin-stimulated Protein Phosphatase, Calcineurin*”. Journal of Biological Chemistry 273 (1998), 13367–13370.

[33] F Rusnak and P Mertz. “Calcineurin: form and function”. en. Physiol. Rev. 80 (2000), 1483–1521.

[34] Bin Sun, Darin Vaughan, Svetlana Tikunova, Trevor P. Creamer, Jonathan P. Davis, and P. M. Kekenes-Huskey. “Calmodulin–Calcineurin Interaction beyond the Calmodulin-Binding Region Contributes to Calcineurin Activation”. Biochemistry 58 (2019), 4070–4085.

[35] Charles R. Kissinger, Hans E. Parge, Daniel R. Knighton, Cristina T. Lewis, Laura A. Pelletier, Anna Tempczyk, Vincent J. Kalish, Kathleen D. Tucker, Richard E. Showalter, Ellen W. Moomaw, Louis N. Gastinel, Noriyuki Habuka, Xinghai Chen, Fausto Maldonado, John E. Barker, Russell Bacquet, and J. Ernest Villafranca. “Crystal structures of human calcineurin and the human FKBP12–FK506–calcineurin complex”. Nature 378 (1995), 641–644.

[36] John Jumper, Richard Evans, Alexander Pritzel, Tim Green, Michael Figurnov, Olaf Ronneberger, Kathryn Tunyasuvunakool, Russ Bates, Augustin Žídek, Anna Potapenko, Alex Bridgland, Clemens Meyer, Simon A. A. Kohl, Andrew J. Ballard, Andrew Cowie, Bernardino Romera-Paredes, Stanislav Nikolov, Rishub Jain, Jonas Adler, Trevor Back, Stig Petersen, David Reiman, Ellen Clancy, Michal Zielinski, Martin Steinegger, Michalina Pacholska, Tamas Berghammer, Sebastian Bodenstein, David Silver, Oriol Vinyals, Andrew W. Senior, Koray Kavukcuoglu, Pushmeet Kohli, and Demis Hassabis. “Highly accurate protein structure prediction with AlphaFold”. Nature 596 (2021), 583–589.

[37] Jolanta Grembecka, Amalia M. Belcher, Thomas Hartley, and Tomasz Cierpicki. “Molecular Basis of the Mixed Lineage Leukemia-Menin Interaction: IMPLICATIONS FOR TARGETING MIXED LINEAGE LEUKEMIAS”. Journal of Biological Chemistry 285 (2010), 40690–40698.

[38] Marcelo J. Murai, Jonathan Pollock, Shihan He, Hongzhi Miao, Trupta Purohit, Adam Yokom, Jay L. Hess, Andrew G. Muntean, Jolanta Grembecka, and Tomasz Cierpicki. “The same site on the integrase-binding domain of lens epithelium–derived growth factor is a therapeutic target for MLL leukemia and HIV”. Blood 124 (2014), 3730–3737.

[39] Paulo C. T. Souza, Riccardo Alessandri, Jonathan Barnoud, Sebastian Thallmair, Ignacio Faustino, Fabian Grünewald, Ilias Patmanidis, Haleh Abdizadeh, Bart M. H. Bruininks, Tsjerk A. Wassenaar, Peter C. Kroon, Josef Melcr, Vincent Nieto, Valentina Corradi, Hanif M. Khan, Jan Domański, Matti Javanainen, Hector Martinez-Seara, Nathalie Reuter, Robert B. Best, Ilpo Vattulainen, Luca Monticelli, Xavier Periole, D. Peter Tieleman, Alex H. de Vries, and Siewert J. Marrink. “Martini 3: a general purpose force field for coarse-grained molecular dynamics”. Nature Methods (2021).

[40] Siewert J. Marrink and D. Peter Tieleman. “Perspective on the Martini model”. Chem. Soc. Rev. 42 (16 2013), 6801–6822.

[41] Sunhwan Jo, Taehoon Kim, Vidyashankara G. Iyer, and Wonpil Im. “CHARMM-GUI: A web-based graphical user interface for CHARMM”. Journal of Computational Chemistry 29 (2008), 1859–1865.

[42] Berk Hess, Henk Bekker, Herman J. C. Berendsen, and Johannes G. E. M. Fraaije. “LINCS: A linear constraint solver for molecular simulations”. Journal of Computational Chemistry 18 (1997), 1463–1472.

[43] Szilárd Páll, Artem Zhmurov, Paul Bauer, Mark Abraham, Magnus Lundborg, Alan Gray, Berk Hess, and Erik Lindahl. “Heterogeneous parallelization and acceleration of molecular dynamics simulations in GROMACS”. The Journal of Chemical Physics 153 (2020), 134110.

[44] Kresten Lindorff-Larsen, Stefano Piana, Kim Palmo, Paul Maragakis, John L. Klepeis, Ron O. Dror, and David E. Shaw. “Improved side-chain torsion potentials for the Amber ff99SB protein force field”. Proteins: Structure, Function, and Bioinformatics 78 (2010), 1950–1958.

[45] “Numerical integration of the cartesian equations of motion of a system with constraints: molecular dynamics of n-alkanes”. Journal of Computational Physics 23 (1977), 327–341.

[46] Tom Darden, Darrin York, and Lee Pedersen. “Particle mesh Ewald: An Nlog(N) method for Ewald sums in large systems”. The Journal of Chemical Physics 98 (1993), 10089–10092.

[47] Jing Huang, Sarah Rauscher, Grzegorz Nawrocki, Ting Ran, Michael Feig, Bert L. de Groot, Helmut Grubmüller, and Alexander D. MacKerell. “CHARMM36m: an improved force field for folded and intrinsically disordered proteins”. Nature Methods 14 (2017), 71–73.

[48] Gareth A. Tribello, Massimiliano Bonomi, Davide Branduardi, Carlo Camilloni, and Giovanni Bussi. “PLUMED 2: New feathers for an old bird”. Computer Physics Communications 185 (2014), 604–613.

[49] Riccardo Capelli, Anna Bochicchio, GiovanniMaria Piccini, Rodrigo Casasnovas, Paolo Carloni, and Michele Parrinello. “Chasing the Full Free Energy Landscape of Neuroreceptor/Ligand Unbinding by Metadynamics Simulations”. Journal of Chemical Theory and Computation 15 (2019), 3354–3361.

[50] Riccardo Capelli, Paolo Carloni, and Michele Parrinello. “Exhaustive Search of Ligand Binding Pathways via Volume-based Metadynamics”. Journal of Physical Chemistry Letters 10 (2019), 3495–3499.

[51] Alessandro Barducci, Giovanni Bussi, and Michele Parrinello. “Well-Tempered Metadynamics: A Smoothly Converging and Tunable Free-Energy Method”. Phys. Rev. Lett. 100 (2 2008), 020603.

[52] Toby W. Allen, Olaf S. Andersen, and Benoît Roux. “Energetics of ion conduction through the gramicidin channel”. Proceedings of the National Academy of Sciences 101 (2004), 117–122.

[53] Smita Matkar, Austin Thiel, and Xianxin Hua. “Menin: a scaffold protein that controls gene expression and cell signaling”. en. Trends Biochem. Sci. 38 (2013), 394–402.

[54] Aibin Shi, Marcelo J. Murai, Shihan He, George Lund, Thomas Hartley, Trupta Purohit, Gireesh Reddy, Maksymilian Chruszcz, Jolanta Grembecka, and Tomasz Cierpicki. “Structural insights into inhibition of the bivalent menin-MLL interaction by small molecules in leukemia”. Blood 120 (2012), 4461–4469.

[55] Hagen Hofmann, Andrea Soranno, Alessandro Borgia, Klaus Gast, Daniel Nettels, and Benjamin Schuler. “Polymer scaling laws of unfolded and intrinsically disordered proteins quantified with single-molecule spectroscopy”. Proceedings of the National Academy of Sciences 109 (2012), 16155–16160.

[56] Rahul K. Das and Rohit V. Pappu. “Conformations of intrinsically disordered proteins are influenced by linear sequence distributions of oppositely charged residues”. Proceedings of the National Academy of Sciences 110 (2013), 13392–13397.

[57] Zoran Obradovic, Kang Peng, Slobodan Vucetic, Predrag Radivojac, Celeste J Brown, and A Keith Dunker. “Predicting intrinsic disorder from amino acid sequence”. en. Proteins 53 Suppl 6 (2003), 566–572.

[58] Rakesh Trivedi and Hampapathalu Adimurthy Nagarajaram. “Intrinsically Disordered Proteins: An Overview”. International Journal of Molecular Sciences 23 (2022).

[59] J M Gargano, T Ngo, J Y Kim, D W Acheson, and W J Lees. “Multivalent inhibition of AB(5) toxins”. en. J. Am. Chem. Soc. 123 (2001), 12909–12910.

